# Scalable time-resolved single-cell multiomics simultaneously profiles chromatin state, newly synthesized and steady-state transcriptomes

**DOI:** 10.64898/2026.12.07.771871

**Authors:** William Gao, Qi Qiu, Dongming Liang, Ying Li, Fan Li, Hongjie Zhang, Julia Leu, Jingli Cai, Kiran Musunuru, Guo-li Ming, Junwei Shi, Wenli Yang, Hongjun Song, Sarah Tishkoff, Hao Wu

**Author notes:** These authors contributed equally: W.G., Q.Q., and D.L. Correspondence should be addressed to W.G., H.W.

## Abstract

Current single-cell transcriptomic and multiomic atlases measure only steady-state RNA abundance, conflating RNA synthesis with degradation and leaving systematic blind spots in how chromatin states and post-transcriptional turnover jointly control gene expression. Existing time-resolved single-cell methods rely on labor-intensive biochemical enrichment with separate sequencing of newly synthesized (new) and pre-existing (old) RNA libraries, custom plate or microfluidic platforms, or harsh chemical recoding conditions that compromise RNA recovery and chromatin integrity—limiting broad adoption, data quality and *in vivo* tissue profiling. Here we developed a mild, enrichment-free *in situ* reaction that chemically recodes 4-thiouridine (4sU)-labeled RNA within intact cells or nuclei prior to single-cell capture, enabling seamless integration with widely adopted commercial droplet platforms without altering downstream library construction. This generalizable chemistry powers scNT-seq3, which profiles new and old RNA with library complexity comparable to standard single-cell RNA-seq, and scMultiome NT-seq, which jointly profiles chromatin accessibility alongside internally normalized new and old RNA from a single library in the same nucleus. Applying these assays to neuronal stimulation, the maturing postnatal mouse brain labeled *in vivo*, and human cardiomyocyte differentiation, we show that differential RNA stability uncouples steady-state RNA from chromatin states, whereas newly synthesized RNA tracks promoter and enhancer accessibility more faithfully and nominates enhancer–gene links missed by total RNA. Integrating these maps with sequence-to-function modeling prioritized noncoding *de novo* variants in congenital heart disease predicted to disrupt or create transcription factor binding motifs. Together, scNT-seq3 and scMultiome NT-seq provide a readily adoptable multimodal framework for jointly dissecting epigenetic, transcriptional and post-transcriptional regulation across cultured cells and primary tissues.

## Introduction

Cellular RNA abundance reflects the balance between RNA synthesis and degradation^1^. Transcription factors (TFs) acting on accessible *cis*-regulatory elements, including promoters and enhancers, control RNA synthesis^2^, whereas RNA-binding proteins (RBPs), microRNAs and RNA modifications control RNA degradation^3^. However, single-cell transcriptomic and multiomic assays that pair chromatin accessibility with gene expression measure total RNA abundance and therefore cannot separate these regulatory contributions. As a result, chromatin state is routinely compared against a steady-state RNA readout that integrates past transcription and transcript-specific decay rather than newly synthesized RNA output.

Metabolic RNA labeling adds this missing temporal dimension. Nucleoside analogs such as 4-thiouridine (4sU) or 5-ethynyluridine (5-EU) are incorporated into newly synthesized (“new”) RNA, which is distinguished from pre-existing (“old”) RNA either by biochemical enrichment or, for 4sU, by enrichment-free chemical recoding that introduces T-to-C substitutions, enabling direct inference of RNA synthesis and degradation rates^4,5^. Metabolic-labeling-based single-cell RNA sequencing (scRNA-seq) methods fall into three categories: plate-based assays (scSLAM-seq^6^, NASC-seq^7^ and scEU-seq^8^) offer high sensitivity but are limited in scale and costly; combinatorial-indexing methods (sci-fate^9^) achieve high throughput but require manual split-and-pool procedures and custom indexing reagents; and microwell- or droplet-based methods (Well-TEMP-seq^10^, scNT-seq^11^ and scNT-seq2^12^) streamline single-cell capture but rely on custom devices and post-lysis on-bead recoding, precluding co-assays that require intact cells or nuclei. Because of these barriers, time-resolved scRNA-seq has remained confined mainly to specialized laboratories rather than routine atlas-scale or primary-tissue studies. Although *in situ* recoding has recently been adapted to the standardized 10x Genomics 3′ workflow^13–15^, reported implementations either convert 4sU inefficiently^14,15^ or pair formaldehyde crosslinking with harsh recoding conditions (NOTE-seq^13^), requiring extra reverse-crosslinking and reverse-transcription steps, reducing transcript recovery and lacking compatibility with chromatin accessibility profiling.

Linking RNA kinetics to chromatin state in the same cell poses an additional challenge, as the recoding chemistry must preserve native chromatin accessibility. PerturbFate^16^ recently achieved joint profiling of chromatin accessibility with new and old RNA by combining 5-EU labeling with split-and-pool combinatorial indexing, providing a scalable, cost-efficient platform for cultured cells. However, 5-EU-labeled transcripts must be biotinylated by click chemistry and physically separated by streptavidin pull-down, requiring multi-step library construction and separate amplification and sequencing of new and old RNA libraries. Consequently, new-to-total RNA ratios (NTRs) are not internally normalized within a single library and depend on enrichment and wash stringency, per-cell RNA and ATAC complexity is lower than on commercial droplet platforms, and whether 5-EU can efficiently label new RNA in primary mammalian tissues *in vivo* remains unclear. A generalizable framework that co-profiles chromatin accessibility and time-resolved transcriptomes without biochemical enrichment—with high per-cell data quality, on widely accessible commercial platforms and in primary tissues labeled *in vivo*—is therefore still lacking.

Here we present a generalizable, mild *in situ* chemical recoding approach that converts 4sU-labeled RNA into T-to-C substitutions within intact cells or nuclei while preserving transcriptome complexity and native chromatin accessibility. Requiring only a single 15-min incubation with common reagents—and no biochemical enrichment, custom oligonucleotides, custom enzymes or specialized hardware—the reaction drops directly upstream of commercial single-cell assays without modifying downstream library preparation workflows. Pairing this chemistry with the 10x Genomics 3′ workflow yields scNT-seq3, and pairing it with the 10x Genomics Multiome workflow yields scMultiome NT-seq for joint profiling of chromatin accessibility alongside internally normalized new and old RNA from a single library in the same nucleus. After benchmarking both assays against standard commercial workflows and published time-resolved methods across 10x Genomics, Drop-seq and instrument-free templated emulsification, we applied them to mouse cortical neuron stimulation, the postnatal mouse brain labeled *in vivo*, and human iPSC-to-cardiomyocyte differentiation. Across cultured cells and primary tissues, scNT-seq3 and scMultiome NT-seq separate chromatin-driven transcription from post-transcriptional RNA stability, establishing an accessible framework for adding a temporal dimension to single-cell multiomics.

## Results

### Development of scNT-seq3 for time-resolved single-cell transcriptomics on a widely used commercial droplet platform

We previously developed scNT-seq and scNT-seq2^11,12^, which pair Drop-seq with an on-bead TimeLapse^17^ reaction after droplet breakage. Although sensitive, these assays require custom microfluidics, capture <5% of input cells, and perform recoding after lysis, precluding multiomic co-assays that require intact cells or nuclei. We therefore sought a platform-agnostic chemical recoding reaction performed *in situ* prior to single-cell capture. SLAM chemistry (alkylation of 4sU by iodoacetamide) has been applied *in situ* in fixed cells^9,13,14^, but harsh conditions degrade RNA recovery. Using on-bead conversion^11,12^ on Drop-seq as a reference (**Fig. S1a**), we evaluated the standard SLAM condition (50 °C, 50% DMSO for 15 min) used for bulk RNA, lysed single cells (scSLAM-seq^6^ and NASC-seq^7^) or formaldehyde-crosslinked cells (sci-fate^9^ and NOTE-seq^13^). While T>C conversion rates matched on-bead TimeLapse chemistry, library complexity dropped by ∼50% at matched sequencing depth (**Fig. S1b–d**). Systematic optimization of temperature and solvent identified a milder condition (37 °C, 20% DMSO for 15 min; “mild SLAM”) that restored transcript recovery while maintaining robust T>C conversion (**Fig. S1e–j**).

Because mild SLAM is completed before encapsulation, it can be placed upstream of any single-cell transcriptomics platform without altering downstream hardware or library construction. Integrating mild SLAM with the 10x Genomics 3′ v4 (GEM-X) workflow established scNT-seq3 (**Fig. 1a**), adding only a 15-min incubation of methanol-fixed cells. In a human K562 and mouse embryonic fibroblast (MEF) species-mixing experiment, scNT-seq3 matched the standard 10x workflow in collision rate (1.4% versus 1.8%) and library complexity at 10,000 raw reads per cell (median 6,228 versus 6,410 transcripts in K562; 6,584 versus 6,556 in MEFs; **Fig. 1b–c**). At the same depth, scNT-seq3 detected 1.3- to 2.0-fold more transcripts per cell than earlier droplet- and microwell-based time-resolved methods^10–12,18^ in K562 cells (**Fig. 1d**, left) and 2.0- to 3.5-fold more than combinatorial-indexing methods^9,19^ in HEK293T cells (**Fig. 1d**, right). In a separate 10x on-chip multiplexing (OCM) benchmark comparing mild SLAM against the harsher condition (50 °C, 50% DMSO) used in sci-fate^9^ and NOTE-seq^13^ (**Fig. S2a**), mild SLAM retained ∼87% of untreated-control transcripts after 2 h of 4sU labeling versus ∼61% under harsher conditions (**Fig. S2b**). Although T>C substitution rates were modestly lower under mild SLAM, they remained >40-fold above background (**Fig. S2c**). As expected, labeled new RNA fractions increased with labeling duration (**Fig. 1e**) and were higher for unspliced than for spliced transcripts (**Fig. S2d**).

**Figure 1:**
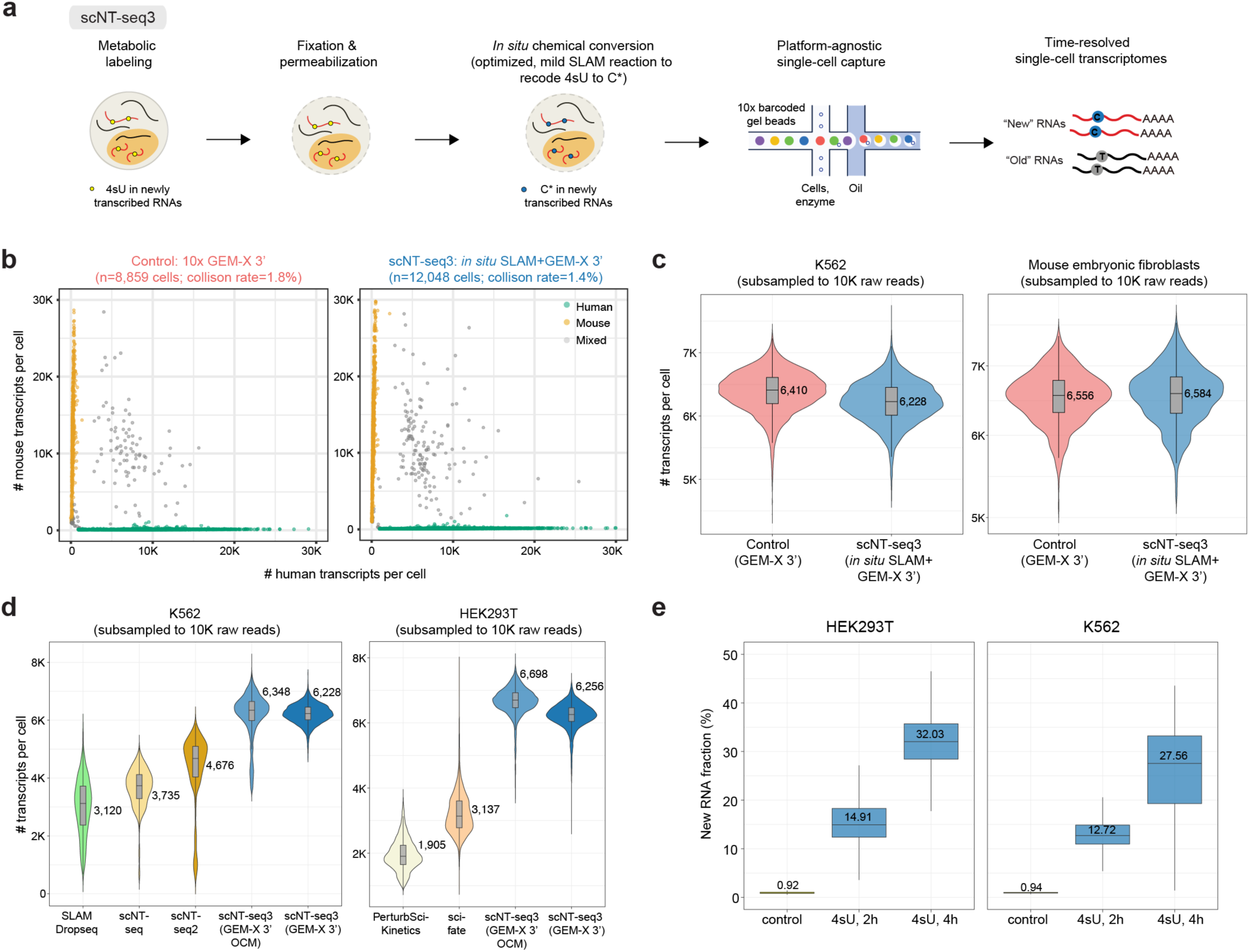
Development of scNT-seq3. (**a**) scNT-seq3 workflow. Cells are metabolically labeled with 4sU and fixed in methanol, followed by an optimized “mild” *in situ* SLAM chemical conversion (20% DMSO, 37 °C, 15 min) that recodes 4sU so that it is read as a T>C substitution. Subsequently, cells are loaded on the 10x Genomics Chromium instrument for droplet encapsulation. Downstream library preparation follows the standard 10x Genomics protocol and yields time-resolved transcriptomes in which T>C-containing (“new”) and unconverted (“old”) transcripts are distinguished. **(b)** Species-mixing (barnyard) plots for the standard 10x Genomics GEM-X 3′ workflow (control) and scNT-seq3, using K562 (human) and MEF (mouse) cells labeled with 100 μM 4sU for 4 hours. **(c)** Number of transcripts (UMIs) detected per cell in the species-mixing experiment after downsampling to 10,000 raw reads per cell**. (d)** Comparison of RNA library complexity (transcripts detected per cell after downsampling to 10,000 raw reads per cell) between scNT-seq3 and other time-resolved scRNA-seq methods. OCM, on-chip multiplexing. **(e)** New-to-total RNA ratio (NTR) as a function of labeling time.

Further analyses confirmed technical reproducibility, biological validity and cross-platform portability. Spliced-to-total RNA ratios matched untreated controls, indicating that 4sU labeling and mild SLAM did not substantially alter RNA processing (**Fig. S2e**). Total expression and NTRs were highly reproducible across replicates (**Fig. S2f–g**), and TFs showed higher NTRs than housekeeping genes, reflecting faster turnover (**Fig. S2h**). RNA half-lives estimated from scNT-seq3 correlated well across labeling durations (**Fig. S2i**) and with independent measurements from bulk TimeLapse-seq (**Fig. S2j**) and transcriptional inhibition (**Fig. S2k**). Finally, applying the same mild SLAM reaction upstream of an instrument-free templated-emulsification platform (Illumina PIP-seq) yielded high-quality time-resolved transcriptomes whose gene-level NTRs strongly correlated with 10x-based scNT-seq3 (**Fig. S3**). Together, these results establish scNT-seq3 as a platform-agnostic, time-resolved scRNA-seq workflow that preserves the sensitivity and simplicity of standard commercial assays.

### Development of scMultiome NT-seq for joint profiling of chromatin accessibility and time-resolved transcriptomes

Standard single-nucleus multiomic assays link chromatin accessibility to total nuclear RNA abundance, which reflects not only RNA synthesis but also nuclear retention, processing, export and degradation. To relate chromatin state more directly to recent transcriptional output, we developed scMultiome NT-seq, which jointly profiles chromatin accessibility together with newly synthesized and pre-existing RNA in the same nucleus.

We first tested whether mild SLAM preserves native chromatin accessibility. In bulk K562 ATAC-seq, mild SLAM retained nucleosomal periodicity, whereas harsher SLAM conditions (50 °C, 50% DMSO) disrupted it (**Fig. S4a–b**), and accessibility profiles remained highly concordant with untreated controls whether mild SLAM preceded or followed Tn5 transposition (**Fig. S4c–f**). We then coupled mild SLAM to the 10x Genomics Multiome platform: nuclei undergo isolation, Tn5 transposition, 15-min mild SLAM recoding, droplet encapsulation and standard joint ATAC and RNA library construction (**Fig. 2a**). In a K562–MEF species-mixing experiment, scMultiome NT-seq showed a collision rate comparable to standard 10x Multiome (1.25% versus 3.57%; **Fig. 2b**). At 10,000 raw reads per cell, ATAC metrics matched standard Multiome (in K562 nuclei: median TSS enrichment 15.1 versus 14.9, FRiP 0.38 versus 0.39, and 6,776 versus 6,616 fragments per nucleus), while RNA complexity was modestly lower (4,090 versus 5,102 transcripts in K562; 3,435 versus 4,534 in MEFs; **Fig. 2c**). Benchmarked against published PerturbFate^16^ data—the only other single-cell assay jointly profiling chromatin accessibility with new and old RNA—scMultiome NT-seq achieved substantially higher quality across all ATAC and RNA metrics at matched depth (for example, median TSS enrichment 15.1 versus 6.2 and 4,090 versus 1,238 transcripts per cell; **Fig. 2c**), with the caveat that the datasets derive from different human cell lines (K562 and A375). Moreover, because T>C recoding eliminates click-chemistry biotinylation and streptavidin pull-down, both new and pre-existing RNA are read from a single library, providing internally normalized NTRs independent of enrichment efficiency or relative sequencing depth. Chromatin accessibility tracks matched standard Multiome and bulk ATAC-seq (**Fig. 2d**), labeled transcripts were cleanly separated from background (median NTR 36.1% versus 1.5% without SLAM; **Fig. 2e**), nuclear NTRs exceeded whole-cell scNT-seq3 levels as expected (**Fig. 1e**), and all modalities were highly reproducible across batches (**Fig. S5**).

**Figure 2:**
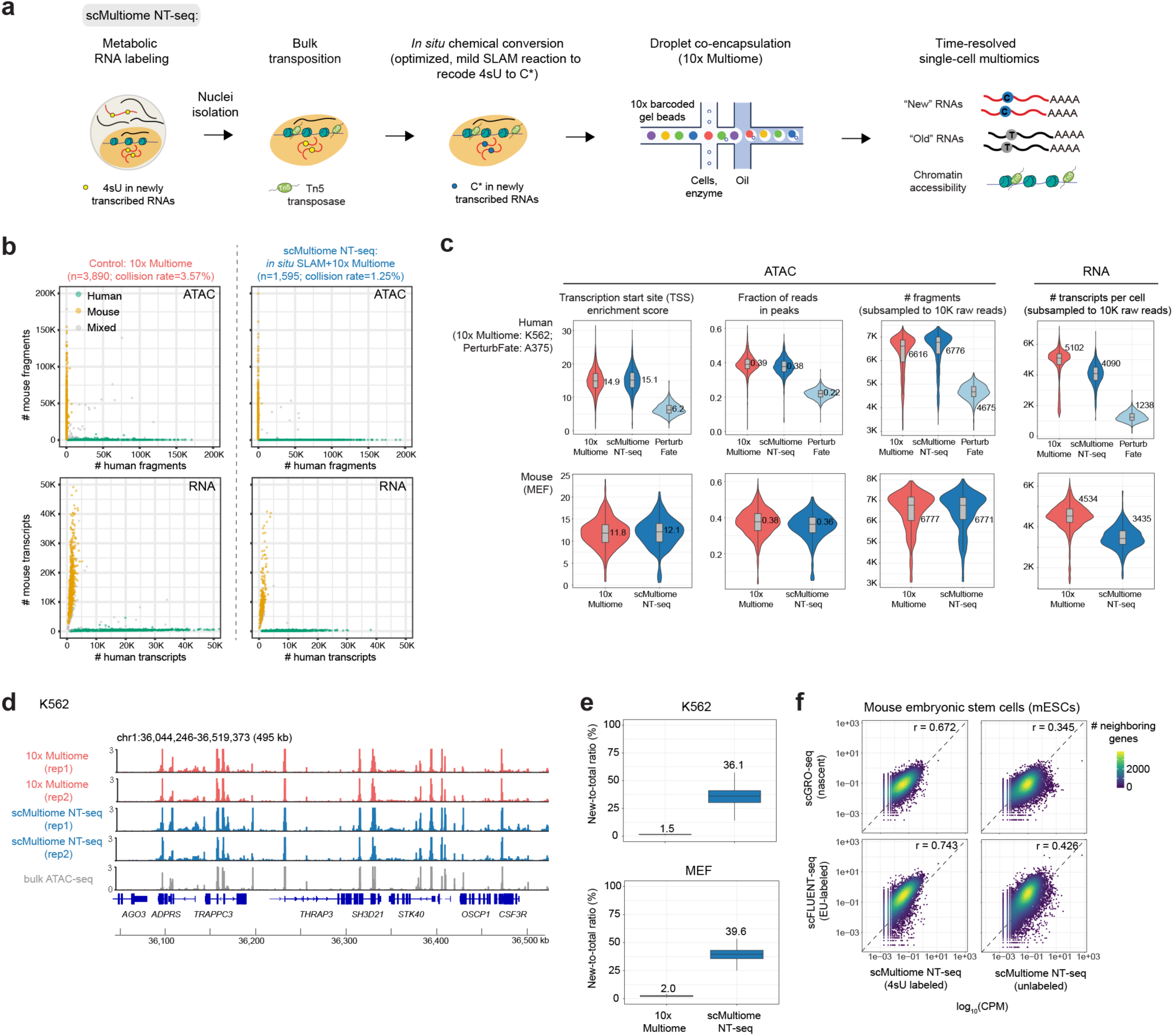
Development of scMultiome NT-seq. (**a**) scMultiome NT-seq (Tn5-first) workflow, which includes 4sU metabolic labeling, nuclei isolation, Tn5 transposition, *in situ* mild SLAM chemical conversion, droplet encapsulation and standard library preparation with the 10x Genomics Multiome assay, yielding chromatin accessibility together with internally normalized new and pre-existing RNA from a single RNA library without biochemical enrichment. (**b**) Species-mixing (barnyard) plots for standard 10x Multiome (control) and scMultiome NT-seq in an experiment with K562 (human) and MEF (mouse) cells, shown separately for ATAC fragments and RNA transcripts. (**c**) Comparison of ATAC and RNA quality control metrics between standard 10x Multiome, scMultiome NT-seq and published PerturbFate data. Fragment and transcript counts were computed after downsampling to 10,000 raw reads per cell. 10x Multiome and scMultiome NT-seq data are from K562 cells (top) and MEFs (bottom); PerturbFate data are from A375 cells. (**d**) Genome browser tracks of chromatin accessibility for a representative region in K562 cells profiled with the indicated methods. 10x Multiome and scMultiome NT-seq data are shown as pseudobulk. (**e**) New-to-total RNA ratios (NTRs) for K562 and MEF nuclei labeled for 4 hours with 100 μM 4sU and profiled by standard 10x Multiome (no SLAM treatment) or scMultiome NT-seq. (**f**) Comparison of 4sU-labeled (new) and unlabeled (old) RNA levels from scMultiome NT-seq with scGRO-seq and scFLUENT-seq data from mouse embryonic stem cells. Mean expression across all cells is shown on a log scale.

To increase sample throughput and reduce per-sample cost, we integrated MULTI-seq^20^ lipid-oligonucleotide barcoding into scMultiome NT-seq (**Fig. S6a**). In species-mixing experiments with SLAM-treated and untreated cells, species identity and T>C conversion rates matched barcode assignments, confirming full MULTI-seq compatibility (**Fig. S6b–e**). Finally, in mouse embryonic stem cells labeled with 4sU for 1 h, new RNA correlated more strongly than unlabeled RNA with nascent RNA profiles from scGRO-seq^21^ (engaged RNA polymerases) and scFLUENT-seq^22^ (10-min 5-EU enrichment) (**Fig. 2f**), confirming that scMultiome NT-seq new RNA profile reports ongoing transcription. Altogether, scMultiome NT-seq adds enrichment-free, time-resolved RNA profiling to a widely accessible commercial multiomic workflow with optional multiplexing and minimal protocol modification.

### Time-resolved multiomics uncovers distinct chromatin–synthesis relationships during neuronal activation

scNT-seq3 and scMultiome NT-seq are particularly suited to dynamic processes in which ongoing transcription diverges from steady-state RNA abundance, such as neuronal activation^23^. Primary cortical neurons from E16.5 mouse embryos were cultured for 5 days, stimulated with potassium chloride (KCl) for 0 to 6 h, and labeled with 4sU during the final hour (**Fig. 3a**), a pulse duration that maximized labeled transcript detection without perturbing global transcription (**Fig. S7a–d**). To minimize batch effects, we multiplexed samples across both scNT-seq3 (on-chip multiplexing) and scMultiome NT-seq (SLAM-first with MULTI-seq barcoding; **Fig. S7e**), profiling chromatin accessibility and nuclear new RNA alongside whole-cell time-resolved RNA across excitatory neurons (Ex), inhibitory neuron subtypes (Inh), radial glial progenitors (RG) and non-neuronal cells (**Fig. 3b; Fig. S7f**). Library complexity was consistent across time points (**Fig. S7g–h**), and KCl induced a clear temporal trajectory from resting (0 h) through short-term (1–2 h) to prolonged (4–6 h) stimulation in both chromatin and RNA profiles, most prominently in Ex neurons as expected (**Fig. S7i–j**). Subsequent analyses therefore focused on Ex neurons.

**Figure 3:**
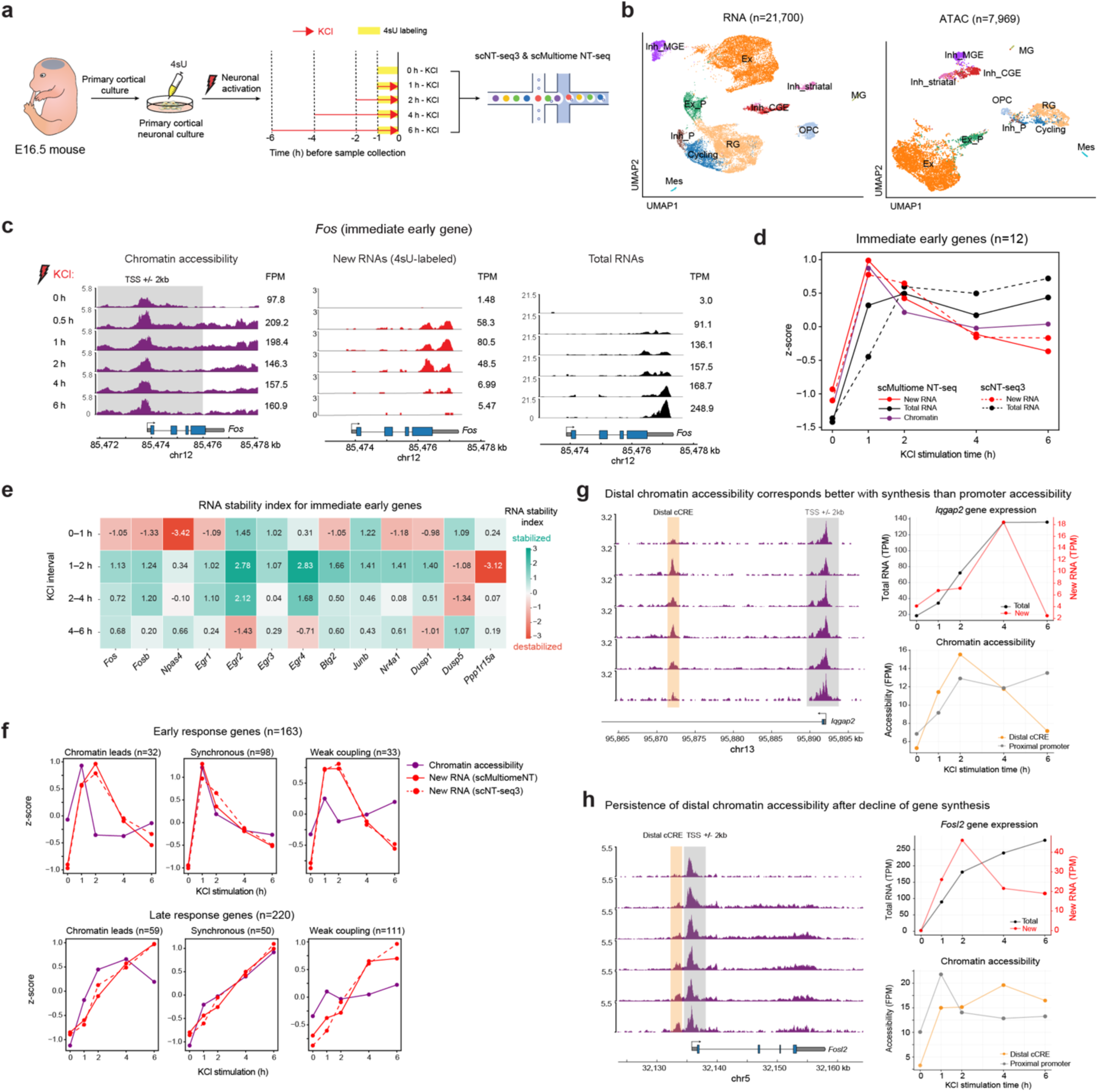
Time-resolved single-cell multimodal analysis of mouse neuronal stimulation *in vitro*. (**a**) Experimental design. Cortical cells were isolated from E16.5 mouse embryos, cultured for 5 days in vitro, stimulated with potassium chloride (KCl) for 0, 1, 2, 4, or 6 hours and labeled with 4sU for the last hour of stimulation. (**b**) UMAP of integrated scNT-seq3 and scMultiome NT-seq datasets. (**c**) Chromatin accessibility, new RNA, and total RNA at the Fos locus in Ex neurons profiled using scMultiome NT-seq. (**d**) New RNA, total RNA and promoter chromatin accessibility across KCl stimulation for immediate early genes (n = 12) defined in Tyssowski et al. 2018^1^. (**e**) RNA stability index for immediate early genes across stimulation intervals. (**f**) Early- and late-response genes, grouped by the temporal relationship between promoter chromatin accessibility and new RNA. (**g**) Example of a distal element whose accessibility corresponds more closely to RNA synthesis (proxied by new RNA) than promoter accessibility does. (**h**) Example of a distal element that remains accessible after RNA synthesis has declined.

Neuronal stimulation elicits an early wave of immediate early genes (IEGs, such as *Fos* and *Jun*) followed by a late wave including *Bdnf*^23,24^. Judged by total RNA alone, IEGs rose or remained elevated throughout stimulation, which could suggest sustained transcription. New RNA, however, showed that IEG synthesis peaked within 1–2 h and then declined, closely tracking promoter accessibility (**Fig. 3c–d**). Consistent with a recent bulk metabolic RNA labeling study reporting widespread activity-dependent RNA stabilization, including *Fos* mRNA^25^, whole-cell scNT-seq3 measurements showed that many IEG transcripts are post-transcriptionally stabilized upon sustained activation in Ex neurons (**Fig. 3e; Fig. S8**). Comparing changes in new and total RNA across stimulation intervals identified early- and late-stabilized and destabilized gene sets (**Fig. S8**), with early-stabilized genes forming the largest group. Our single-cell multimodal data extend these observations to chromatin: during prolonged stimulation of Ex neurons, IEG promoter accessibility and synthesis decline together while total RNA persists, making total RNA a poor proxy for underlying chromatin state.

Because new RNA reports transcriptional activity at each time point, we hierarchically clustered genes by their new RNA trajectories to define early- and late-response genes more accurately. We then examined the temporal relationship between promoter chromatin accessibility and RNA synthesis within each group (**Fig. 3f**). Among early-response genes (n = 163), promoter accessibility peaked before RNA synthesis for 32 genes (“chromatin leads”), accessibility and synthesis changed synchronously for 98 genes, and the remaining 33 genes showed weak coupling (upper panels in **Fig. 3f**). The same three categories were present among late-response genes (n = 220; 59, 50 and 111 genes, respectively) (lower panels in **Fig. 3f**). The large fraction of weakly coupled late-response genes suggests chromatin regulation that is not reflected in proximal promoter accessibility, such as dependence on distal enhancers.

Finally, we examined how distal candidate *cis*-regulatory element (cCRE) accessibility relates to promoter accessibility and new RNA synthesis. For many genes, such as *Fos* and *Egr4*, enhancer accessibility mirrored promoter accessibility and new RNA (Fig. S9). For others, distal cCRE dynamics diverged from the proximal promoter: the late-response gene *Iqgap2* harbors an early-peaking distal element that tracks new RNA more closely than its late-peaking promoter (**Fig. 3g**), whereas for the early-response gene *Fosl2*, both the promoter and an upstream cCRE open before synthesis peaks, but the upstream element remains accessible after promoter accessibility and synthesis decline (**Fig. 3h**). This persistent accessibility may reflect a memory-like chromatin state facilitating reactivation, a hypothesis requiring future testing. Altogether, scMultiome NT-seq resolves chromatin and transcriptional dynamics during neuronal stimulation that are obscured in steady-state total RNA.

### Time-resolved single-cell multiomics *in vivo* uncovers cell-type–specific regulatory modules in the postnatal mouse brain

Existing single-cell multiomic assays applied to primary tissues capture only steady-state RNA and cannot separate chromatin-driven transcription from post-transcriptional control across cell types. Joint profiling of chromatin accessibility and metabolically labeled new RNA (via 5-EU-based pull-down) has been demonstrated only in cultured cell lines^16^, and its efficiency in primary tissues *in vivo* remains unclear. In contrast, 4sU enables transgenesis-free systemic labeling *in vivo* as we recently showed that intraperitoneally injected 4sU crosses the blood–brain barrier, labels new RNA across mouse brain regions and cell types with minimal toxicity, and enables cell-type-specific quantification of RNA synthesis and decay^26^. Building on this foundation, we tested whether scNT-seq3 and scMultiome NT-seq can extend transgenesis-free *in vivo* RNA kinetics to commercial droplet platforms and joint chromatin profiling. Two hours after intraperitoneal 4sU injection in postnatal day 7 (P7) mice, we dissociated sliced coronal whole-brain sections for parallel whole-cell scNT-seq3 and single-nucleus scMultiome NT-seq profiling (**Fig. 4a**), enabling integrated analysis of chromatin state, RNA synthesis, RNA stability and total RNA abundance across cell types in the maturing mouse brain.

**Figure 4:**
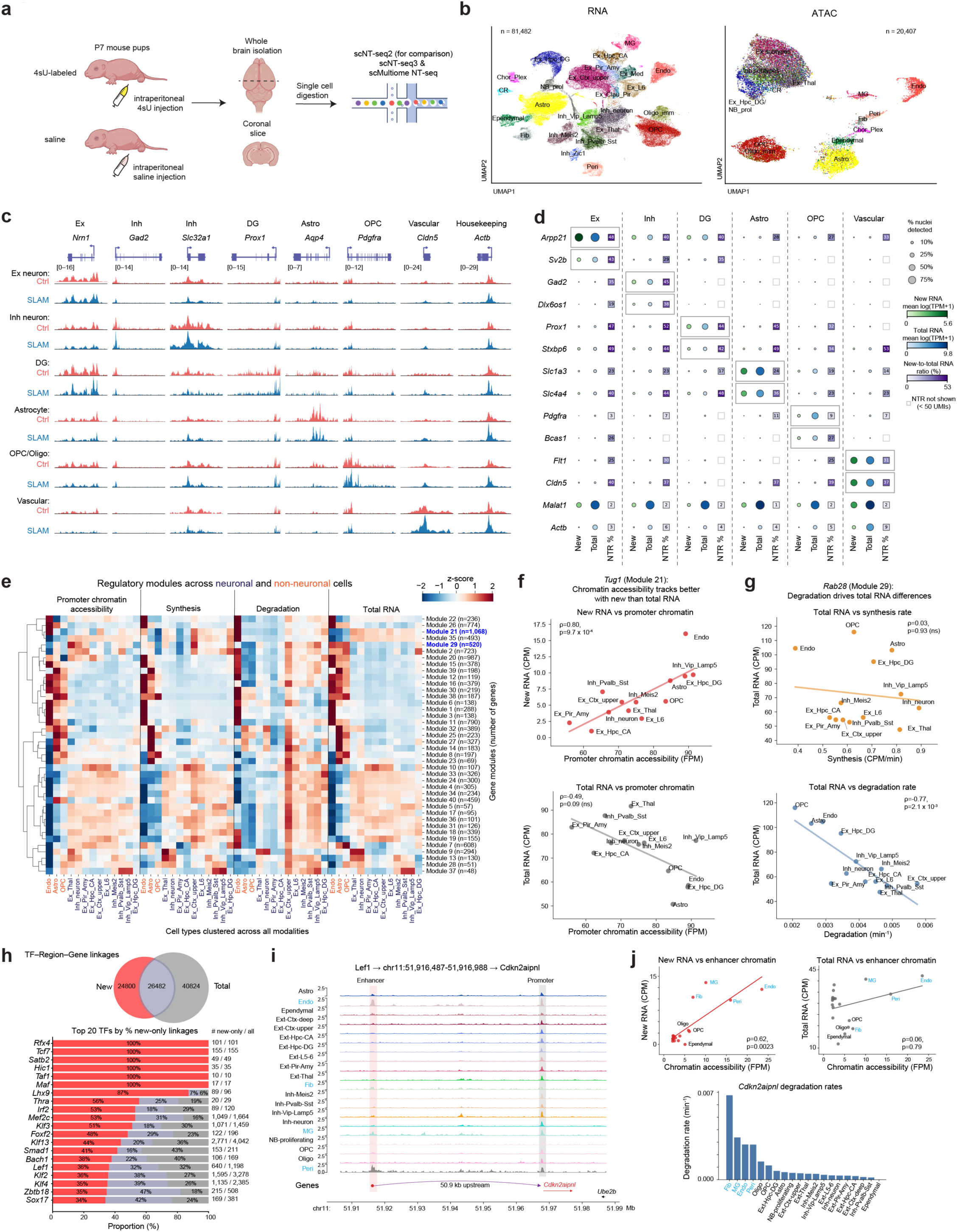
Time-resolved single-cell multimodal analysis of maturing postnatal mouse brain *in vivo*. (**a**) To enable time-resolved profiling in vivo, postnatal day 7 (P7) mice were intraperitoneally injected with 4sU. After 2 h of labeling, a coronal whole-brain section was dissociated for scNT-seq3 and scMultiome NT-seq data generation. scNT-seq2 data were generated for comparison. (**b**) UMAP visualization of annotated cell types based on single-cell/nucleus RNA (left) or ATAC (right) profiles. (**c**) Genome browser views of aggregate chromatin accessibility for major cell types at selected marker gene loci. Red tracks, standard 10x Multiome (control); blue tracks, scMultiome NT-seq (with in situ SLAM treatment). (**d**) Average log-normalized expression of new (green) and total (blue) RNA (color) and percentage of expressing nuclei (dot size) in major cell types for representative cell-type marker genes. Squares indicate new-to-total RNA ratios (NTRs; purple) for the corresponding marker genes. (**e**) Regulatory modules identified by *k*-means clustering of differences across cell types in four measurements: promoter chromatin accessibility, RNA synthesis rate, RNA degradation rate and total RNA abundance. Scaling is performed across rows for each measurement individually. (**f**) *Tug1*, a gene in module 21, for which promoter chromatin accessibility correlates more strongly with new RNA than with total RNA abundance across cell types. (**g**) *Rab28*, a gene in module 29, for which total RNA differences across cell types correlate more strongly with degradation than with synthesis. (**h**) Overlap of TF–region–gene triplets inferred by SCENIC+ using new RNA or total RNA (top), and the 20 TFs with the highest proportion of new-RNA-specific triplets (bottom). (**i**) Genome browser tracks of chromatin accessibility across cell types at the *Cdkn2aipnl* locus, highlighting a putative enhancer located 50.9 kb upstream of the promoter that is linked to *Cdkn2aipnl* only in the new RNA model. (**j**) Correlation across cell types between accessibility of the putative enhancer in (i) and *Cdkn2aipnl* new RNA (left) or total RNA (right), and estimated Cdkn2aipnl degradation rate in each cell type (bottom).

We first benchmarked data quality *in vivo* (**Fig. S10a-c**). At matched sequencing depth (10K reads), scNT-seq3 achieved ∼2.4-fold greater library complexity than scNT-seq2 data generated from P7 whole brains and performed comparably to the standard 10x Genomics workflow without SLAM treatment (median of 4,678 versus 4,987 transcripts per cell; **Fig. S10d**). Relative to standard Multiome controls, scMultiome NT-seq retained ∼88% of the ATAC library complexity and ∼80% of the RNA library complexity (**Fig. S10e-f**). T>C substitution rates in scNT-seq3 and scMultiome NT-seq were ∼22-fold and ∼39-fold above background, respectively (**Fig. S10g-h**), demonstrating robust detection of RNA labeled *in vivo*. Across two biological replicates, we identified the major neuronal and non-neuronal cell types expected in the maturing postnatal mouse brain, including cortical, thalamic and hippocampal neuronal subtypes, astrocytes, oligodendrocyte precursor cells (OPCs) and microglia (MG). Cell-type annotations were supported by established marker genes and by mapping to a published mouse brain reference dataset^27^ (Methods; **Fig. 4b; Fig. S10i**). Cell-type-specific chromatin accessibility profiles at representative marker gene loci were highly similar between scMultiome NT-seq and standard 10x Multiome (**Fig. 4c**). Finally, scMultiome NT-seq resolved new RNA, total RNA abundance and gene-level NTRs for representative marker genes across major brain cell types (**Fig. 4d**).

We next asked how chromatin accessibility, RNA synthesis and RNA degradation jointly establish cell-type–specific total RNA abundance *in vivo*. Across 14 well-sampled major cell types (represented by >250 cells in each technology), we integrated four measurement modalities: promoter chromatin accessibility and estimated nuclear RNA synthesis rates from scMultiome NT-seq, together with total whole-cell RNA abundance and estimated RNA degradation rates from scNT-seq3. *K*-means clustering of these transcriptome-wide profiles identified 40 chromatin–RNA kinetics modules (**Fig. 4e**). In some modules, promoter accessibility and RNA synthesis were tightly coupled across cell types, consistent with transcriptionally driven gene regulation, whereas in others RNA synthesis and total RNA abundance diverged markedly, implicating post-transcriptional regulation. For example, in module 21, which includes *Tug1*, promoter accessibility corresponded substantially more strongly with synthesis rate than with total RNA across cell types, consistent with post-transcriptional buffering of chromatin-linked transcriptional differences (**Fig. 4e, f**). Conversely, in module 29, exemplified by *Rab28*, total RNA abundance was more closely associated with the estimated degradation rate than with the synthesis rate, indicating that cell-type–specific expression in this module is shaped primarily by RNA degradation (**Fig. 4e, g**). Thus, combined measurement of chromatin state, synthesis, degradation and total RNA distinguishes transcriptionally driven gene programs from those modified or maintained post-transcriptionally, a distinction that cannot be made from snapshot measurements of total RNA alone.

We next asked whether pairing distal cCREs with newly synthesized RNAs could refine the inference of TF-driven, enhancer-mediated gene regulatory networks (eGRNs). Using SCENIC+^28^, which integrates chromatin accessibility and gene expression profiles to infer TF–region–gene relationships, we inferred eGRNs using either total RNA counts for all genes (“total RNA” model) or a hybrid input in which new RNA counts were used for target genes and total RNA counts for TFs, to account for the low expression of TFs (“new RNA” model). As expected from the greater sparsity of new RNA counts, the new RNA model yielded fewer TF–region–gene triplets overall (n = 51,282 for new; n = 67,306 for total) (**Fig. 4h**), of which 26,482 were identified by both models. Importantly, the new RNA model identified 24,800 additional triplets that were not recovered using total RNA, and several TFs, including Mef2c, Klf3 and Klf13, were each associated with more than a thousand new-RNA-specific triplets. Thus, new RNA nominates a substantial and complementary set of candidate regulatory interactions that are not discovered when total RNA alone is used as the transcriptional readout.

Enhancer–gene assignment remains challenging because distal regulatory elements act over long distances and need not track steady-state RNA abundance. We reasoned that distal enhancer accessibility should correspond more directly to newly synthesized RNA than to total RNA when transcript stability varies across cell types. Consistent with this, 81% of the 24,800 new-RNA-specific triplets involved regions located >2 kb from the nearest transcription start site (TSS). For example, the new RNA model links a putative enhancer containing a Lef1 binding site, 50.9 kb upstream, to the *Cdkn2aipnl* promoter (**Fig. 4i**). Across cell types, accessibility of this element—highest in non-neuronal cells including endothelial cells, pericytes, fibroblasts and microglia—correlated with new RNA (ρ = 0.62) but not with total RNA (ρ = 0.06) (**Fig. 4j**). This discrepancy reflects cell-type differences in RNA stability: the estimated degradation rate of *Cdkn2aipnl* is highest in those same non-neuronal cell types, allowing the transcript to accumulate to comparable or higher total levels in neurons despite lower new RNA synthesis (**Fig. 4j**). Incorporating newly synthesized RNA thus reveals candidate TF–enhancer–gene links masked by differential RNA stability, though these predictions require experimental validation.

### Time-resolved single-cell multiomics uncovers global changes in RNA stability during human cardiac lineage differentiation

To explore how chromatin accessibility and RNA kinetics interact during dynamic process of lineage specification, we applied scNT-seq3 and scMultiome NT-seq to human induced pluripotent stem cell (hiPSC)-to-cardiomyocyte (CM) differentiation, a tractable model of transient cardiac progenitor states relevant to congenital heart disease (CHD), which affects ∼1% of live births worldwide^29^. Using an established protocol^30^, 40 hiPSC lines were pooled as a cell village and differentiated into hiPSC-CMs over 16 days (**Fig. 5a**). At days 0, 2, 4, 6, 8 and 16, one pooled replicate was labeled with 4sU for 1 h for scMultiome NT-seq (RNA synthesis) alongside a standard 10x Multiome control, while two replicates were labeled for 4 h for scNT-seq3 (whole-cell RNA degradation). Both RNA and ATAC libraries matched standard assay quality (**Fig. S11a–c**). Integrating all datasets captured a continuous trajectory from pluripotency (days 0–2) through endomesoderm progenitors (days 2–4) and cardiac mesoderm commitment (days 4–6) to CM and non-CM lineages (days 6–16) (**Fig. 5b; Fig. S11d–h**), totaling 180,974 cells for RNA (107,960 scNT-seq3, 32,754 scMultiome NT-seq and 40,260 standard 10x Multiome) and 73,014 nuclei for ATAC.

**Figure 5:**
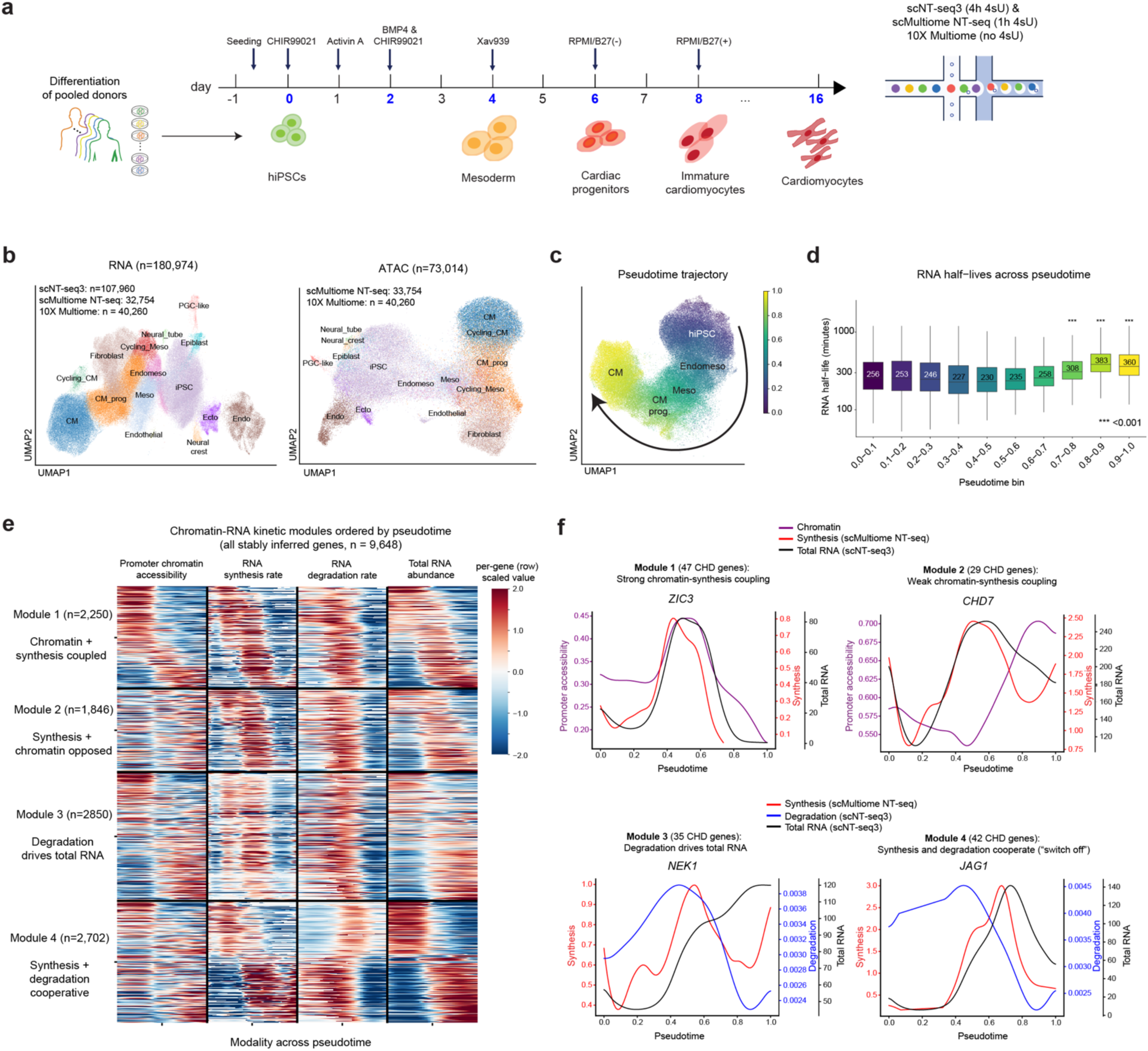
Time-resolved single-cell multimodal analysis of human cardiac differentiation. (**a**) Pooled human induced pluripotent stem cells (hiPSCs) were differentiated into cardiomyocytes, with single-cell suspensions sampled at days 0, 2, 4, 6, 8, and 16 of differentiation. Cells were labeled with 4sU for 4 h for scNT-seq3 and for 1 h for scMultiome NT-seq. A standard 10x Multiome dataset was also generated for comparison. **(b)** RNA and ATAC UMAPs of the integrated single-cell datasets. **(c)** Palantir pseudotime trajectory from iPSCs to cardiomyocytes (CMs). **(d)** Distribution of transcriptome-wide RNA half-lives across differentiation pseudotime. **(e)** Hierarchical clustering and module interpretation of highly expressed genes (n=9,648) according to promoter chromatin accessibility, RNA synthesis rate, RNA degradation rate, and total RNA abundance. Each row corresponds to a gene, and each measurement is scaled separately along pseudotime. **(f)** Example of a congenital heart disease (CHD) gene for each regulatory module.

We next examined chromatin accessibility, RNA kinetics and total RNA along the principal differentiation trajectory from hiPSCs through mesoderm to CMs using pseudotime (Fig. 5c). Whole-cell RNA half-lives estimated from scNT-seq3 were shorter in proliferative hiPSCs and intermediate progenitors than in terminal CMs (**Fig. 5d**), suggesting that faster RNA turnover accompanies and may facilitate cell-state transitions, consistent with observations in model organisms^31^. Hierarchical clustering of gene-specific half-life trajectories identified four clusters, with cluster 1 (increasing stability along pseudotime) comprising 51% of genes (**Fig. S12a–b**).

Because RNA-binding proteins (RBPs) and microRNAs (miRNAs) regulate transcript stability through sequence-specific interactions, often within mRNA 3’ UTRs, we sought to identify candidate post-transcriptional regulators of these RNA stability programs. For each cluster, we tested for enrichment of RBP-binding motifs in the 3’ UTRs and further prioritized RBPs whose expression was strongly positively correlated (ρ>0.8) with the corresponding cluster-level half-life trajectory (**Methods**). This analysis nominated several candidate RBP regulators of cluster 1 genes, including CPEB4, an RBP with established roles in cardiomyocytes^32^ (**Fig. S12c-d**). Because our scNT-seq3 libraries primarily capture polyadenylated transcripts and do not comprehensively profile mature miRNAs, we used chromatin accessibility at miRNA loci as a proxy for miRNA expression. Most miRNA loci had the highest chromatin accessibility at the early stage of cardiac differentiation pseudotime, consistent with a role in destabilizing transcripts at these earlier stages. Far fewer miRNA loci were most accessible in CMs, although known CM-specific miRNAs such as mir-1-1 gained accessibility as expected (**Fig. S12e**). By combining enrichment of miRNA seed sequences in cluster-specific 3’UTRs with a strong negative correlation (ρ<-0.8) between locus accessibility and the RNA half-lives of each cluster, we also nominated several candidate miRNA regulators of RNA stability (**Fig. S12f**), including mir-372, which has an established role in stem cell proliferation^33^. As expected, chromatin accessibility at the mir-372 locus was highest in early pseudotime and declined in late pseudotime (**Fig. S12g**). Together, scNT-seq3 reveals global remodeling of RNA stability during human cardiac differentiation and nominates candidate post-transcriptional regulators that may drive these changes.

### Time-resolved single-cell multiomics reveals CHD gene regulation dynamics and facilitates prioritization of non-coding CHD variants during human cardiac lineage differentiation

Extending beyond RNA stability, we then hierarchically clustered expressed genes according to their pseudotime trajectories of promoter chromatin accessibility, RNA synthesis rate, RNA degradation rate and total RNA abundance. This revealed four interpretable modules of gene regulation (**Fig. 5e**). Among known CHD genes^34^, 153 were present in this analysis and were distributed across all four modules (Fig. 5f). Module 1 genes, such as *ZIC3*, show tight temporal coupling between promoter accessibility and synthesis, whereas module 2 genes, such as *CHD7*, show weak or opposing coupling. For module 3 genes, such as *NEK1*, total RNA is largely driven by changes in degradation rather than synthesis along pseudotime. Finally, in module 4, exemplified by *JAG1*, synthesis and degradation act cooperatively: total RNA is high when synthesis is high and degradation is low, and low when both are reversed. Together, these findings indicate that CHD genes are subject to distinct regulatory architectures, and suggest that the most relevant regulatory layer for modulating their expression – chromatin regulation, RNA synthesis or RNA stability – may differ between genes during early stages of human cardiac differentiation.

Beyond gene-level analysis, we next asked whether time-resolved multiomic data could aid the interpretation of noncoding variants in CHD. We first tested whether new RNA improves enhancer–gene prediction using scE2G^35^, a model that combines chromatin accessibility features with the correlation between element accessibility and gene expression across single cells. In K562 scMultiome NT-seq data, computing this correlation from new RNA instead of total RNA modestly but significantly increased scE2G scores for CRISPR-validated enhancer–gene pairs (n = 309; paired Wilcoxon P = 9.8 × 10^−8^; **Fig. S13a**). We therefore applied scE2G with new RNA to the scMultiome NT-seq cardiac differentiation data and obtained approximately 66,000–69,000 enhancer–gene links per cell type, with greater similarity among mesoderm lineages than between mesoderm and non-mesoderm lineages (**Fig. S13b–c**). We then intersected these linked enhancers with noncoding de novo variants (DNVs) from the Pediatric Cardiac Genomics Consortium trio studies, focusing on the 6,087 single-nucleotide variants (SNVs) previously prioritized (excluding larger insertions and deletions from the 6,590 total prioritized noncoding DNVs^36^; **Fig. 6a**). Of these 6,087 variants, 1,162 (19.1%) were located within ATAC-seq peaks and 829 (13.6%) within enhancers linked to target genes (**Fig. S13d**).

**Figure 6:**
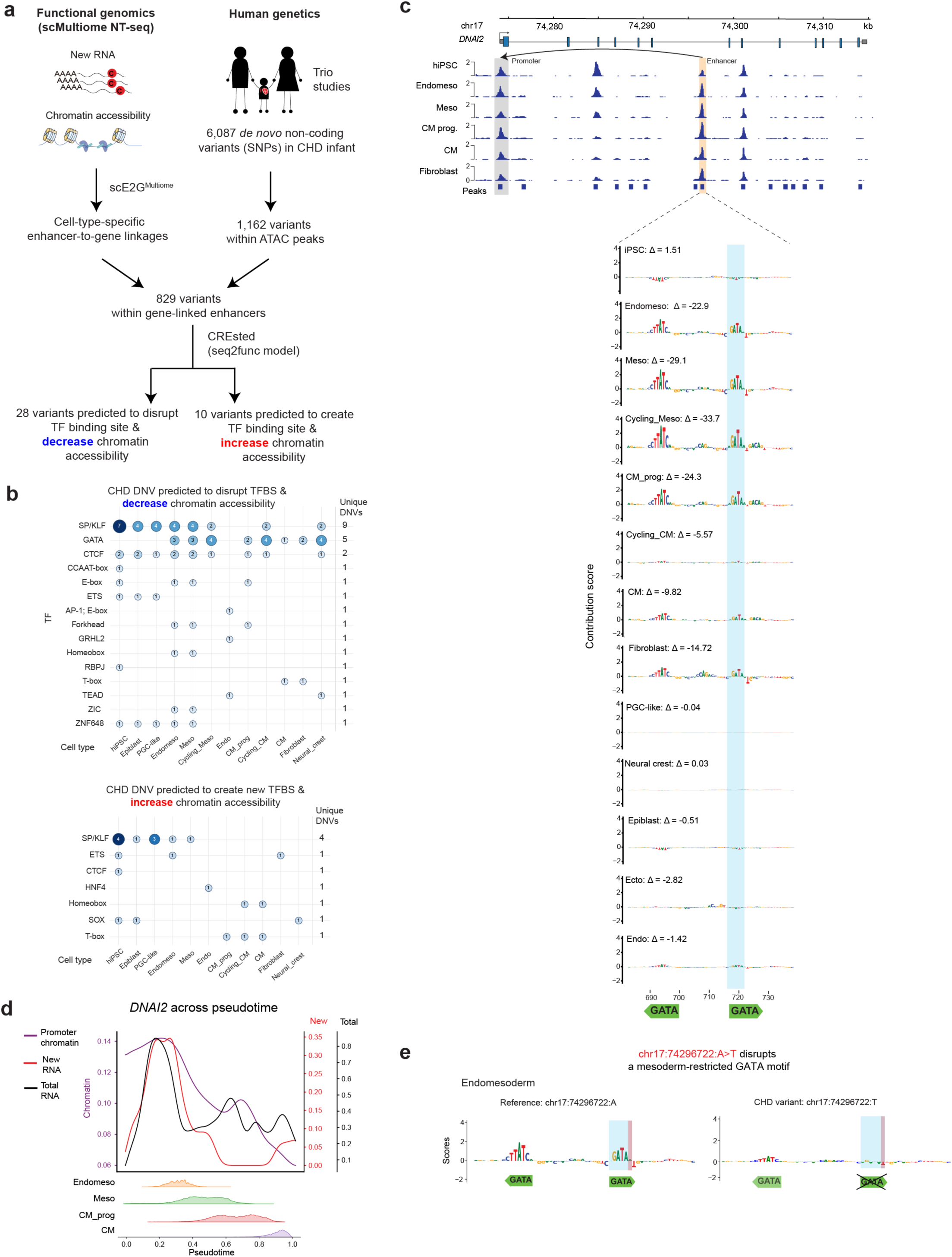
*De novo* congenital heart disease noncoding variant interpretation. **(a)** Strategy for intersecting new-RNA-based enhancer–gene links with noncoding *de novo* variants (DNVs) identified in congenital heart disease (CHD) trio studies. Predicted variant effects on chromatin accessibility were assessed using the deep-learning sequence-to-function model CREsted. **(b)** Summary of CHD DNVs predicted to decrease chromatin accessibility and disrupt a TF binding motif (top) or to increase chromatin accessibility and create a *de novo* TF binding motif (bottom), by TF family and cell type. Some variants are predicted to affect TF binding motifs in multiple cell types. **(c)** A CHD DNV is located within an intronic enhancer linked to *DNAI2*. Top, chromatin accessibility across cell types; bottom, CREsted contribution scores around the variant in each cell type, with the predicted change in accessibility (Δ). The variant is predicted to disrupt a GATA motif specifically along the mesoderm lineage. **(d)** *DNAI2* new RNA, total RNA and promoter chromatin accessibility along differentiation pseudotime. **(e)** *In silico* mutagenesis prediction of the effect of the A>T variant in endomesoderm.

To prioritize variants with the potential to alter gene regulation, we used CREsted^37^ to train a sequence-to-function deep-learning model, on the cell-type-specific chromatin accessibility profiles from this dataset. CREsted assigns nucleotide-resolution contribution scores for predicted chromatin accessibility^37^, in which contiguous high-scoring nucleotides frequently mark TF binding sites, and supports cell-type-resolved in silico mutagenesis (ISM) by predicting the change in chromatin accessibility caused by an alternate allele (Δalt-ref). We prioritized CHD DNVs with Δalt-ref < -5 (decreased accessibility) or Δalt-ref > 5 (increased accessibility) in at least one cell type, which corresponded to the top 4.6% of predicted effect sizes (**Fig. S13e**). For prioritized variants with significant allele-specific activity in a massively parallel reporter assay^36^, the predicted direction of effect agreed with the measured direction for 42 of 66 variants (63.6%; odds ratio = 3.02, *P* = 0.027) (**Fig. S13f-g**). Consistent with the model having learned cell-type-specific regulatory information, sequence features with high contribution scores matched cell-type-specific TF motifs (**Fig. S14a-b**). Moreover, despite being trained exclusively on our *in vitro* data, the model also correctly predicted the direction of effect for variants in human cardiac enhancers validated *in vivo* (**Fig. S14c–e**)^38^, supporting its use for nominating regulatory variants with potential phenotypic consequences.

Of the 114 DNVs with CREsted Δalt-ref < -5, 28 (24.6%) were predicted to disrupt a TF binding motif and decrease accessibility in at least one cell type. Of the 91 DNVs with CREsted Δalt-ref > 5, 10 (11.0%) were predicted to create a de novo TF binding motif and increase chromatin accessibility in at least one cell type. Overall, SP/KLF GC-rich motifs were the most frequently disrupted (**Fig. 6b**). As expected, DNVs disrupting GATA motifs had the highest contribution scores in mesoderm lineage derivatives. More broadly, TF-motif-disrupting variants were most often predicted to act in earlier developmental states, including hiPSCs, endomesoderm and mesoderm progenitors, underscoring the importance of evaluating candidate CHD variants at early stages of human cardiogenesis.

One notable example is a *de novo* chr17:74296722 A>T variant located in an intronic enhancer linked to DNAI2, a gene involved in left-right patterning that has been implicated in congenital heart disease^39^. The new-RNA-based scE2G link was strongest during early pseudotime, spanning the transition from hiPSCs to mesoderm progenitors, when DNAI2 promoter accessibility and RNA synthesis peak (**Fig. 6c-d**). The variant falls within a predicted GATA motif, and nucleotide contribution scores and *in silico* mutagenesis predict that it abolishes this motif and markedly reduces chromatin accessibility of the enhancer, specifically in mesoderm-lineage cell types (**Fig. 6c, e**). Together, these findings suggest that this noncoding variant may impair GATA occupancy during an early developmental transition, thereby reducing the activity of an enhancer predicted to regulate *DNAI2*. Beyond this example, we identified several enhancers linked to genes with known cardiac functions whose chromatin accessibility is predicted to be strongly increased or decreased by a de novo CHD variant (**Fig. S15**). While these predictions await further experimental validation, combining time-resolved multiomic maps with sequence-to-function modeling enables scMultiome NT-seq data to nominate candidate developmental regulatory variants that may contribute to CHD.

## DISCUSSION

Single-cell multiomic assays relate chromatin state to steady-state RNA abundance, conflating synthesis with degradation. By optimizing a mild *in situ* reaction that recodes 4sU-labeled RNA in intact cells and nuclei, we established two scalable methods on widely adopted commercial droplet platforms: scNT-seq3 for time-resolved single-cell transcriptomics, and scMultiome NT-seq for joint chromatin accessibility and time-resolved RNA profiling in the same nucleus. Across neuronal activation, the maturing postnatal mouse brain and hiPSC-to-cardiomyocyte differentiation, adding this temporal dimension separated chromatin-driven transcription from post-transcriptional stability: in stimulated neurons, IEG promoter accessibility and synthesis declined together while stabilized total RNA persisted; in the postnatal mouse brain *in vivo*, integrated measurements separated transcriptionally driven from degradation-driven gene regulatory modules and uncovered TF–regulatory element–target gene links masked by differential RNA stability; and during cardiac differentiation, global RNA stabilization, CHD gene regulatory modules and sequence-to-function modeling prioritized candidate noncoding CHD variants.

Existing time-resolved single-cell assays face trade-offs among sensitivity, throughput, workflow complexity and tissue applicability that have limited broad adoption. Plate-based methods are low-throughput, combinatorial-indexing workflows require manual split-and-pool barcoding with lower per-cell recovery, and custom microfluidic assays rely on specialized hardware and post-lysis chemistry incompatible with intact-nucleus co-assays. While NOTE-seq^13^ adapts *in situ* recoding to 10x 3′ scRNA-seq, formaldehyde crosslinking and harsher recoding conditions require extra steps, reduce transcript recovery by roughly one-third^13^ and disrupt chromatin accessibility. For joint chromatin and time-resolved RNA profiling, PerturbFate^16^ offers high scalability in cultured cells but relies on 5-EU click-chemistry biotinylation, streptavidin pull-down and separate sequencing of new and old RNA libraries, and has not been demonstrated in primary tissues *in vivo*. Through a minimal, enrichment-free upstream chemical modification, scNT-seq3 and scMultiome NT-seq overcome these barriers: both run directly on widely used commercial platforms with unchanged library construction, delivering high per-cell ATAC and RNA quality, internally normalized NTRs from a single library, and compatibility with transgenesis-free *in vivo* 4sU labeling. Their full interoperability with commercial hardware, multiplexing reagents and standard pipelines makes time-resolved multiomics readily adoptable for atlas-scale, developmental, and perturbation studies of both cultured cells and primary tissues.

Our methods also have limitations. First, the milder reaction yields a T>C substitution rate that is ∼20% lower than that of harsher conditions, which slightly reduces the fraction of labeled transcripts that are detected. Second, although in principle compatible with whole cells using a modified cell-preparation workflow, the current implementation of scMultiome NT-seq profiles nuclear RNA; RNA degradation rates were therefore estimated from parallel whole-cell scNT-seq3 data and linked to chromatin accessibility across cell types or pseudotime bins rather than within individual cells. Third, new RNA counts are sparser than total RNA counts, and identifying labeled transcripts from T>C substitutions in short 3′ reads requires statistical correction for incomplete 4sU incorporation and detection. Fourth, 4sU dose and labeling time need to be optimized for each system to balance labeling efficiency against potential perturbation of RNA metabolism, particularly *in vivo*. Finally, the enhancer–gene links and variant effects reported here are computational predictions; the improvement in enhancer–gene prediction from new RNA was modest in the one cell line with CRISPR-based ground truth, and functional validation will be required.

Several extensions can be envisaged. Because the mild *in situ* SLAM reaction is modular and precedes cell or nucleus capture, we have already applied it upstream of Drop-seq, 10x Genomics 3′ scRNA-seq and Multiome, and instrument-free templated-emulsification (PIP-seq) workflows, and it should transfer straightforwardly to other high-throughput single-cell platforms. In parallel, recent strategies that boost the throughput and lower the per-cell cost of 10x Genomics assays—such as sample multiplexing and overloading—can be combined directly with mild SLAM to further improve scalability. Moreover, emerging commercial-platform methods that profile 3D genome architecture (Droplet Hi-C and Paired Hi-C^40^), histone modifications or non-polyadenylated RNAs (TotalX^41^) could be paired with mild *in situ* 4sU recoding, extending time-resolved multimodal profiling beyond chromatin accessibility and polyadenylated mRNAs. More broadly, integrating RNA kinetics into routine single-cell multiomic workflows will help disentangle transcriptional from post-transcriptional mechanisms across development, tissue homeostasis and disease.

## METHODS

### Cell line culturing and metabolic labeling

Human K562 cells (ATCC, CCL-243) were maintained at 37°C with 5% CO2 in RPMI medium supplemented with 10% fetal bovine serum (FBS) (Sigma, F6178) in 10 cm dishes and passaged every 3 days. Mouse embryonic fibroblasts (MEFs; American Type Culture Collection (ATCC), SCRC-1008) were maintained at 37 °C with 5% CO2 in MEF medium (10% FBS, 1% MEM non-essential amino acids; ThermoScientific #11140050, 0.1% beta-mercaptoethanol; ThermoScientific #21985023) and grown to 80% confluency and passaged up to 5 times. MEFs and K562 cells were pooled together at equal cell concentrations for species-mixing experiments. However, due to their larger size, MEFs were sometimes underrepresented in the final library.

J1 Mouse embryonic stem cells (mESC) from ATCC (SCRC-1010) were cultured in the presence of Mitomycin C-inactivated MEFs on 0.1% gelatin-coated (Millipore, ES-006-B) six-well plates in DMEM (Gibco, 11965084) supplemented with 15% fetal bovine serum (Gibco, 16000044), 0.1 mM nonessential amino acid (Gibco, 11140050), 1 mM sodium pyruvate (Gibco, 11360070), 2 mM l-glutamine (Gibco, 25030081), 50 μM 2-mercaptoethanol (Gibco, 31350010), 1 μM MEK inhibitor PD0325901 (Axon Med Chem, Axon 1408), 3 μM GSK3 inhibitor CHIR99021 (Axon Med Chem, Axon 2128) and 1,000 U ml−1 leukemia inhibitory factor (Gemini Bio-Products, 400-495-7). Cells were maintained at 37 °C with 5% CO2 and passaged every 2–3 days.

Cells were labeled with 4-thiouridine (Alfa Aesar, J60679), dissolved in a stock concentration of 1 M in DMSO and then directly added to culture media to the desired concentration. The concentration of 4sU differed depending on the application and cell type, as 4sU incorporation varies across cell types. For K562 and MEF species-mixing experiments, 100 μM 4sU was used for 4-hour labeling. 400 μM 4sU was used for 1-hour labeling in the mESC dataset that was compared against scGRO-seq and scFLUENT-seq.

### Bulk ATAC-seq experimental workflow and computational analysis

To test whether the mild, optimized SLAM reaction (20% DMSO, 15 min at 37 °C) and harsher SLAM reactions (50% DMSO at 50 °C) affected chromatin accessibility—and whether reaction order relative to transposition mattered—we performed bulk ATAC-seq on K562 cells comparing untreated controls against both SLAM-first (in situ mild SLAM recoding followed by Tn5 tagmentation, matching the scMultiome NT-seq workflow) and Tn5-first (Tn5 tagmentation followed by mild SLAM recoding) orders (Fig. S4). We used the 10x nuclei isolation protocol (Demonstrated Protocol CG000365), followed by tagmentation using the Diagenode Tn5 enzyme (Cat. No. C01080002). After nuclei isolation, the input number of nuclei per transposition reaction was 12.5K, so the reaction was proportionally scaled down 4x from the 50,000 nuclei reaction in the Diagenode protocol. ATAC libraries were deeply sequenced using a P2 flow cell on a NextSeq 1000 sequencer.

For downstream processing, the Nextera adapter “CTGTCTCTTATACACATCT” was trimmed from the raw FASTQ reads using cutadapt v5.0^42^. Trimmed reads were aligned to the hg38 reference genome using bowtie2 v2.5.4 --very-sensitive. PCR duplicates were removed using picard v3. hg38 v2 blacklisted regions and non-autosomal reads were also filtered out. Remaining reads were used to call peaks on each sample individually using macs2^43^ callpeak -t $bam_file --format BAM --name $sample_name --gsize hs --nomodel --shift -100 --extsize 200 --keep-dup all --call-summits. Bedtools v2.31.1^44^ intersect was used to identify intersecting peaks shared across all samples. featureCounts v2.0.6^45^ was used to generate the count matrix. Differential accessibility analysis was performed with DESeq2 using the design formula: accessibility ∼ batch (1 vs 2) + condition (SLAM-first, Tn5-first, or no SLAM).

### scNT-seq3 protocol

A detailed protocol is available here: https://www.protocols.io/view/scnt-seq3-single-cell-new-transcript-sequencing-ve-jv4hcn8t7. Briefly, cells are labeled with 4sU for a user-specified duration. Typically concentrations of 4sU are between 100 μM and 1 mM, although 4sU toxicity may differ across cell types and may require optimization^46^. After labeling, cells are fixed in 80% methanol in PBS and stored at -80C. On the day of the scNT-seq3 experiment, the methanol-PBS solution was removed, and cells were resuspended in 1 ml of rehydration buffer. In situ chemical conversion is performed using the “mild” SLAM reaction (final concentration: 10 mM iodoacetamide, 500 mM Na_3_PO_4_ [pH 8.0], 20% DMSO) at 37°C for 15 minutes. The rest of the experimental protocol is unchanged from the 10x 3’ v4 Gene Expression workflow. For these scRNA-seq libraries, we performed deep sequencing on either a NextSeq 1000/2000 or NovaSeqX using the run parameters Read 1 (28 bp), i7 index 1 (10 bp), i5 index 2 (10 bp), Read 2 (90 bp).

### Illumina (PIP-seq) based time-resolved metabolic labeling protocol

Our mild in situ SLAM reaction is platform-agnostic, enabling detection of new and old transcripts in non-microfluidics platforms including the Illumina PIP-seq-based platform (Illumina Single Cell 3′ RNA Prep, T10 kit). Rather than isolating single cells using microfluidics, this method uses vortexing to form water-in-oil particle-templated instant partitions (PIPs) that contain individual cells and allow for single-cell lysis, mRNA capture, and cell-specific transcript barcoding^47^. To adapt this within a time-resolved approach, we performed 4sU metabolic labeling, followed by DSP-methanol fixation per the Illumina scRNA-seq protocol, followed by the mild in situ SLAM reaction prior to PIP generation via vortexing. The rest of the protocol followed the standard Illumina protocol (Fig. S3a). We performed deep sequencing on NextSeq 1000 using the recommended run parameters Read 1 (45 bp), i7 index 1 (10 bp), i5 index 2 (10 bp), Read 2 (72 bp). On Basespace, we performed BCL-convert and DRAGEN Single Cell RNA-seq to generate aligned BAM files. To make these files compatible with Dynast, primary alignments were annotated with cell-barcode (CB), gene (GX), mismatch (MD), and fragment-identifier (UB) tags. Because PIP-seq lacks a conventional sequence UMI, the UB was constructed from the 3-base binning index (BI) encoded in Read 1 with the reference contig, strand, and strand-aware 5’ alignment coordinate, which represents the intrinsic molecular identifier (IMI) generated by random cDNA fragmentation. Dynast count was then run using the filtered cell barcodes and forward-strand assignment.

We compared fresh K562 cells to DSP-methanol fixed cells that were either treated with the *in situ* SLAM reaction or without treatment (ctrl). Only the SLAM reaction condition showed high T>C conversion rates with a high signal-to-noise ratio while not affecting library complexity (**Fig. S3b-c**). The gene-level new-to-total ratios were highly correlated to our scNT-seq3 (10x-based) time-resolved workflow (**Fig. S3d**).

### scMultiome NT-seq protocol

A detailed protocol is available here: https://www.protocols.io/view/single-cell-multiome-new-transcript-sequencing-scm-gzn7bx5hp. Briefly, cells are labeled with 4sU for a user-specified duration. After labeling, cells can be used directly for scMultiome NT-seq or frozen at -80C for long-term storage. Nuclei lysis is performed using a slightly modified version of Demonstrated Protocol CG000365, which reduces the volume of wash buffer used during the wash steps. After nuclei isolation, in situ chemical conversion is performed using the “mild” SLAM reaction (final concentration: 10 mM IAA, 500 mM Na_3_PO_4_ (pH 8.0), 20% DMSO) at 37C for 15 minutes. The reaction is quenched and followed by additional wash steps. If sample multiplexing is desired, this can be performed using the optional MULTI-seq workflow. Otherwise, nuclei are transposed according to the 10x Multiome workflow. The rest of the protocol is unchanged from the 10x Multiome workflow. For the scRNA-seq libraries, we performed deep sequencing on either a NextSeq 1000/2000 or NovaSeqX using the run parameters Read 1 (28 bp), i7 index 1 (10 bp), i5 index 2 (10 bp), Read 2 (90 bp). For the ATAC libraries, we used the parameters Read 1 (50 bp), i7 index 1 (8 bp), i5 index 2 (24 bp), Read 2 (49 bp).

### Computational analysis of metabolically labeled scRNA-seq component

To obtain the T>C conversion rates from our raw reads, we used dynast (v1.0.1)^48^. The computational scripts are available in https://github.com/wgao688/Time_resolved_single_cell_multiomics. Briefly, FASTQ read 1 (R1) and read2 (R2) were aligned using STARSolo (v2.7.9a.) using dynast align, which uses a more permissive read mapping to account for the possibility of T>C substitution. By default, dynast align is compatible with Drop-seq, sci-fate, and 10x 3’ v2-v3. For other technologies such as 10x multiome, we provided an alternative whitelist but used the same STARSolo mapping parameters. After dynast align, we ran dynast consensus to reconstruct full molecules based on shared UMI and cell barcode, as this allows for the possibility of identifying a T>C substitution in a longer read 2.

Then, dynast count was used to construct the count matrix and summarize the T>C conversion rates for each cell. The count matrix obtained from dynast count was then used for downstream analyses in scanpy (v1.11.5), with the labeled counts stored in the ‘labeled_TC’ layer and the total counts stored in ‘total’ layer. Since not all nascent transcripts will incorporate 4sU, further statistical modeling of new transcripts can be performed using dynast estimate (‘labeled_TC_est’ layer). However, as noted previously^49^, dynast estimate can distort the labeled and unlabeled counts at the single-cell level, especially when the uncorrected T>C conversion rate is low. Therefore, we opted not to further correct the T>C conversion rate using dynast estimate for the *in vitro* applications (KCl neuronal stimulation, hiPSC-CM differentiation). In contrast, dynast estimate was used for the in vivo P7 brain application to account for slight differences in 4sU bioavailability in different brain regions. All downstream analyses were performed using cell-type-level pseudobulk profiles, thereby reducing sensitivity to cell-level estimation noise.

Using the total RNA layer, we annotated cell types after preprocessing in scanpy. This involved normalization and log-transformation of the raw counts, highly variable gene selection for PCA. Prior to construction of the nearest neighbor graph, batch correction was performed (see more details for each application). We then called leiden clusters using an initial resolution of 0.5, followed by marker gene identification and cell type annotation. For multiomic datasets, we then intersect the RNA modality cells with the ATAC modality and transferred their cell type annotations.

### Computational analysis of snATAC-seq datasets

While cellranger-arc can be run on scMultiome NT-seq datasets for initial quality control, it will slightly underestimate the number of transcripts as its STARSolo parameters do not account for the increased T>C mutation rate. Additionally, it will not obtain the additional ‘labeled_TC’ layer that is obtained using dynast for the RNA modality. Therefore, for scMultiome NT-seq datasets, we use chromap^50^ (v0.2.6-r490) + dynast instead of cellranger-arc.

Chromap performs computational read mapping of scATAC-seq in a fast and efficient manner. First, a genome index was constructed once using the chromap index command for mm10 and hg38 genome builds. Alignment of ATAC reads was performed using chromap -t 32 --preset atac -x $INDEX -r $GENOME -1 <R1> -2 <R3> -o <OUTPUT> -b <R2> --barcode-whitelist $WHITELIST --read-format bc:8:-1:- , where R1, R2, and R3 correspond to the outputs from 10x Genomics cellranger-arc mkfastq and the whitelist corresponds to the ATAC barcode whitelist for 10x multiome. The resulting output is a fragment file, which was loaded into SnapATAC2 for downstream analysis.

In SnapATAC2^51^ (v2.9.0), we loaded all fragment files for each experiment together according to the “atlas-scale” vignette provided. Only cell barcodes with TSS enrichment score>7 and number of fragments>1000 were retained for downstream leiden clustering. High-quality ATAC barcodes were then intersected with high-quality RNA barcodes to obtain a smaller subset of high-quality multimodal cells for all downstream analyses. For these multimodal cells, we performed label transferring to annotate the ATAC dataset. For visualization purposes, the multimodal dataset (ATAC+RNA) modalities were integrated together in Seurat (v5.3.1)/Signac (v1.17.1) for the in vitro neuronal stimulation dataset. The ATAC modality UMAP embedding was visualized using peakVI^52^ (v1.4.2) for the in vivo mouse dataset and iPSC-CM cardiomyocyte differentiation dataset, as we observe that this resulted in better separation of discrete cell types for the mouse brain, and a more continuous differentiation trajectory for the iPSC-CM dataset.

### Library complexity analysis

For fair comparison of the library complexity across technologies, we used custom scripts (one for RNA and one for ATAC) to downsample the raw FASTQ reads to 10,000 reads for each cell barcode. For the RNA modality, we then ran STARSolo align (v2.7.9a)^53^ under settings adapted to each technology based on the R1 structure, which varied based on its UMI length, cell barcode length, and position of these two sequences. The default parameters for dynast align needed to be altered for some technologies depending on their R1 and R2 structures. For the ATAC modality, we ran chromap under the settings noted in “Computational analysis of snATAC-seq datasets”.

### Mouse cortical neuronal culture and activity stimulation

*In vitro* neuronal cultures were obtained from dissected embryonic day 16.5 (E16.5) mouse cortices of mixed sex (Charles River). Cortical neurons were dissociated with papain (Worthington) and plated on six-well plates at a density of ∼600,000 cells per well. Plates were pre-coated with poly-L-ornithine (30 mg/mL; Sigma, P2653). Mouse cortical neuronal cultures were maintained in Neurobasal medium (Gibco, 21103049) supplemented with B27 (Gibco, 17504044), 2 mM GlutaMAX (Gibco, 35050061), and 1× penicillin–streptomycin (Gibco, 15140122). Mouse experiments were conducted in accordance with the ethical guidelines of the National Institutes of Health and with the approval of the Institutional Animal Care and Use Committee of the University of Pennsylvania.

After 5 days of *in vitro* culture, primary cortical cultures were stimulated with a final concentration of 55 mM KCl for various durations (0, 0.5, 1, 2, 4 and 6 hours). On the night prior to KCl stimulation, spontaneous depolarization was suppressed using 1 μM tetrodotoxin (Tocris, 1078) and 50 μM D-AP5 (Tocris, 01-061-0). For metabolic labeling, neuronal cultures were incubated with medium supplemented with 1 mM 4sU. After 1 h of labeling, cells were washed once with PBS, digested in 0.05% trypsin-EDTA (Gibco, 25300054) for 20 min at 37 °C and harvested in PBS with a cell scraper. To prevent transcription during the digestion stage, the trypsin-EDTA buffer was supplemented with 30 μM Actinomycin D (MilliporeSigma, A9415).

Note that for the KCl-0.5 condition, only the last 30 minutes of 4sU labeling were under the stimulation condition. Therefore, this condition was primarily used for exploring the chromatin and total RNA dynamics and not used for RNA kinetics analysis.

### KCl neuronal stimulation dataset generation and analysis

Due to the number of timepoints, we used the multiplexing version of scNT-seq3 and scMultiome NT-seq to generate single-cell datasets. scNT-seq3 datasets were generated using the 10x Genomics 3’ v4 on-chip multiplexing (OCM) kit, which allows for loading 4 samples into different wells prior to GEM generation, which results in one overall pool. In total, eight samples can be loaded onto one OCM chip, generating two pools of encapsulated barcodes. For the first pool, we loaded KCl-0 (no SLAM), and three *in situ* SLAM-treated samples: KCl-0, KCl-0.5, and KCl-1. For the second pool, we loaded KCl-0.5 (no SLAM) and three *in situ* SLAM-treated samples: KCl-2, KCl-4, KCl-6. For scMultiome NT-seq, we used MULTI-seq barcoding to pool multiple conditions together. For pool 1, we used three MULTI-seq barcodes to label KCl-0, KCl-0.5, and KCl-1 prior to pooling into one 10x Multiome reaction. For pool 2, we used three MULTI-seq barcodes to label KCl-2, KCl-4, and KCl-6 prior to pooling into one 10x Multiome reaction.

After FASTQ demultiplexing, we used dynast to align the reads for each pool to the mm10 reference genome and produce an AnnData object containing new and total transcript layers. These AnnData objects were loaded into scanpy for standard preprocessing. Doublets were removed using scrublet. For scNT-seq3 datasets, high-quality cells were defined as those with >1000 UMI and % mito < 20%. For scMultiome NT-seq, we used joint ATAC + RNA metrics for filtering nuclei, retaining those with ATAC TSS enrichment > 7, ATAC # fragments > 1000, RNA UMI > 300, RNA % mito < 40. scNT-seq3 and scMultiome NT-seq datasets were integrated together using Seurat using scTransform + canonical correlation analysis.

### *In vivo* metabolic labeling in postnatal mouse brain

Metabolic labeling was performed in mice, with injection of 1.2 mg/g of 4sU. Through dose-dependent optimization, this concentration was selected to enable reliable detection of newly synthesized transcripts while avoiding detectable cytotoxicity^26^. At postnatal day 7 (P7), mice were injected for 2 hours with 4sU, a duration that has previously been demonstrated to result in stable and mostly uniform delivery of the 4sU to the brain based on spatial transcriptomic analyses^26^. Fresh P7 brains were sliced along a coronal plane just superior to the cerebellum using a Zivic Instruments brain slicer and immediately transferred to a microcentrifuge tube for papain digestion using the Worthington Biochemical Papain Dissociation protocol, which was supplemented with 30 μM Actinomycin D (MilliporeSigma, A9415) immediately before use to inhibit de novo transcription during dissociation. After digestion, the single-cell suspension was split into two aliquots for each mouse, one for scNT-seq3 and one for scMultiome NT-seq. The scNT-seq3 sample was immediately fixed in 80% methanol for 30 minutes and then stored at - 80C until the scNT-seq3 experiment. For the scMultiome NT-seq experiment, the sample was stored in neuronal freezing media (1:1 ratio of H3 medium and 20% DMSO in FBS). H3 medium consists of 1:1 DMEM/F12 and Neurobasal supplemented with 1X N-2, 20 mL B27 without vitamin A, 1X GlutaMAX, 1X MEM-NEAA, and 0.1 mM 2-mercaptoethanol).

### Postnatal mouse brain dataset computational analysis

After generating scNT-seq2, scNT-seq3 and scMultiome NT-seq sequencing libraries from P7 mouse brains, we used dynast to convert the raw sequencing reads into count matrices for analysis in scanpy. After initial preprocessing of each dataset, we combined all count matrices together and filtered cells to those with RNA UMIs > 500 and % mitochondrial < 20% for all technologies. scMultiome NT-seq nuclei were further filtered to only those with high ATAC quality using these criteria: TSS enrichment score > 5, # fragments > 1000. These datasets were then integrated using Harmony^54^ (harmonypy v0.0.10) together with a reference dataset^27^ from the P56 mouse brain. After harmonization, leiden clusters were obtained using a resolution of 0.5. Each leiden cluster was queried against the reference dataset for the most common cell type annotation. Additionally, the top 50 marker genes per cluster were used for a literature search to identify supporting marker genes. Together, these two approaches were used to obtain a consensus cell type annotation.

To identify genes with shared regulatory strategies in the mouse brain, we integrated cell-type-level measurements of promoter accessibility, RNA synthesis, RNA degradation, and total RNA abundance. Analysis was restricted to 4sU-SLAM-treated cells, and cell types with at least 250 cells in both scMultiome NT-seq (for chromatin and synthesis) and scNT-seq3 (for degradation and total RNA). Genes containing missing or nonfinite values in any modality were excluded. Each modality was then independently log transformed. For each gene, the mean across cell types was subtracted to obtain a scaled value reflecting the degree of deviation from an average value. To prevent differences in measurement scale causing one modality to dominate hierarchical clustering, each modality was divided by the single global root-mean-square value calculated across all genes.

Genes were then partitioned into 40 modules by k-means clustering, after evaluating resolutions from 10 to 80 modules, with this number of modules determined to provide higher-resolution regulatory patterns while maintaining reasonable module sizes. For visualization of cluster regulatory patterns, the centroid value of gene module was calculated for each cell type and modality and then z-scored to visualize their patterns across all cell types. Finally, to examine the relationships across the four modalities, Pearson correlations were computed across all cell types within each module.

### *In vitro* human pluripotent stem cell (hiPSC) to cardiomyocyte differentiation protocol

Human induced pluripotent stem cells (hiPSCs) were differentiated into cardiomyocytes using a feeder-free monolayer protocol based on temporal modulation of Wnt/GSK3 signaling (adapted from Lian et al., 2012). We used a hiPSC village consisting of 40 ancestry-diverse donors in our initial seeding of stem cells, to reduce biases that can arise from performing cardiac differentiation using a single line. The differentiation protocol is available here: https://www.protocols.io/view/directed-cardiac-lineage-differentiation-of-human-x54v922bzl3e/v2/references.

In summary, hiPSCs were maintained in StemMACS iPS-Brew XF on gelatin-coated plates and passaged in iPS-Brew XF supplemented with 2 μM thiazovivin at a seeding density of approximately 0.12–0.7 × 10^6^ cells per well. Differentiation was initiated (Day 0) by replacing the medium with iPS-Brew containing 1 μM CHIR99021. After 18 h, cultures were switched to RPMI 1640 supplemented with B27 lacking insulin and 100 ng/mL Activin A. On Day 2, cells received RPMI/B27 (without insulin) containing 5 ng/mL BMP4 and 1 μM CHIR99021 to promote mesoderm formation. Wnt signaling was subsequently inhibited on Day 4 by treatment with 1 μM XAV939 in RPMI/B27 (without insulin) to direct cardiac specification. On Day 6, cultures were returned to RPMI/B27 lacking insulin, and from Day 9 onward were maintained in RPMI/B27 containing insulin, supplemented with 0.5× penicillin/streptomycin and 1× L-glutamine. Medium was replaced every other day until Day 16. By the end of differentiation, cultures displayed spontaneous beating and expressed established cardiomyocyte markers, including the pan-cardiomyocyte marker TNNT2 and ventricular markers IRX4 and MYH7.

### hiPSC to cardiomyocyte differentiation time-resolved data generation

To capture chromatin accessibility and time-resolved transcription across the continuum from iPSCs to cardiomyocytes, we sampled cells at day 0, 2, 4, 6, 8, and 16. We generated two biological replicates, in which the same 40 donors were pooled together and differentiated at different times. We then generated two scNT-seq3 replicate datasets, sampling each of these 6 timepoints. For scNT-seq3, we labeled the cells for 4 hours, since our focus was on whole cell RNA degradation. For corresponding biological replicates of these two batches, we performed scMultiome NT-seq for one replicate and standard 10x Multiome for another replicate.

### hiPSC to cardiomyocyte differentiation computational analysis

We used dynast to obtain time-resolved (labeled_TC layer = new, and total layer) count matrices for all days of differentiation (day 0, 2, 4, 6, 8, 16), with one scNT-seq3 and one Multiome NT-seq (batch 1) or 10x Multiome (batch 2) library per sample. Since each of the days is a pool of 40 unique donor iPSCs, we needed to account for the possibility that an apparent T>C conversion relative to the human reference genome (hg38) is a donor-specific SNP. Therefore, we performed whole genome sequencing (WGS) for each of the 40 donors. First, we used the Read1 and Read2 as inputs to dynast align to produce a non-demultiplexed BAM file. We then used the WGS and this BAM file as inputs to vireo (v0.5.9) + cellsnp-lite (v1.2.3), which probabilistically assigns each cell barcode to a donor or leaves them as “unassigned” or “doublet”. After this, we split the BAM file into donor-demultiplexed BAM files. In parallel, we then performed the rest of the dynast steps, which include creating a consensus BAM (dynast consensus) and identifying the T>C conversions (dynast count) to create a count matrix. To account for the donor-specific SNPs, during the dynast count step, we used additional parameters --snp-threshold 0.5 --snp-min-coverage 5 --snp-csv <SNP_CSV>. These first two parameters automatically filter out possible SNPs for single-nucleotide sites in which at least 50% of reads show a substitution relative to hg38, with at least 5 supporting reads. The third parameter masks the genomic coordinates provided in <SNP_CSV>, for which the genomic SNPs from WGS were supplied.

scNT-seq3, 10x Multiome, and scMultiome NT-seq datasets across the days were integrated using scVI^55^ (v1.4.2), using the total raw count layer, specifying “technology” (scNT-seq3 / scMultiome NT-seq / 10x multiome) as the batch key, and regressing out categorical covariates (differentiation day, as well as continuous covariates (% ribosomal protein transcripts, % mitochondrial transcripts, log_10_ UMI).

After integration, we performed leiden clustering on the integrated embedding using a resolution of 0.5 and performed additional subclustering where necessary (e.g., distinguishing neural crest from neural tube). Each cluster was annotated using the top 50 marker genes and informed by the proportion of each cell type across differentiation days. After cell type annotation, we performed scVI integration again on just the mesoderm trajectory from hiPSCs through endomesoderm, mesoderm and cardiac progenitors to cardiomyocytes. We then used this final scVI embedding for pseudotime analysis. The pseudotime was obtained by using Palantir (v1.3.3)^56^, specifying iPSCs as the initial state and cardiomyocyte as the terminal state.

### Inference of RNA synthesis and degradation rates

The RNA kinetic rates (synthesis and degradation rates) were calculated from time-resolved metabolic labeling datasets by solving a system of two ordinary differential equations: dT/dt = α – γT and dN/dt = α – γN, where T is the total RNA, N is the newly synthesized (labeled) RNA, t is time, α is the synthesis rate, and γ is the degradation rate. The RNA synthesis and degradation rates were calculated in units of counts per million (CPM)/min for synthesis and min^−1^ for degradation. Since the synthesis and degradation are noisy at low expressions, we only computed them for genes with the new RNA CPM >2 and the total RNA CPM >5.

Using the computed γ, the RNA half-life (t_1/2_) is computed as log(2)/γ where log() is the natural logarithm. We computed the RNA kinetics using RNAkinetoscope^26^, a custom package that computes RNA synthesis and degradation rates from single-cell data.

For the in vivo mouse brain and cardiac differentiation systems, we computed RNA synthesis and degradation using a local quasi-steady state in which synthesis and degradation rates remain constant during the short 4sU labeling period, enabling a closed-form estimation of both parameters for new and total RNA from a single labeling pulse. These assumptions are reasonable for the timescale and design of our experiments. The P7 mice were not subjected to any acute transcriptional perturbation, and most cell types are fully terminally differentiated. For the iPSC-CM differentiation system, the steady-state assumption is reasonable, since the changes in total RNA within the 1h (scMultiome NT-seq) and 4h (scNT-seq3) pulse are expected to be small relative to the changes that occur across 16 days. Therefore, each cell can be reasonably treated as locally stationary during labeling, even as the population is not assumed to be at steady state along the entire developmental trajectory.

To account for the sparsity of single-cell data, we compute RNA kinetics at the cell-type pseudobulked level for the *in vivo* mouse brain for all cell types with at least 250 cells in each technology. For the iPSC-CM differentiated dataset, we computed RNA kinetics along the inferred pseudotime by using metacells, in which all counts from the 30 nearest neighbors of each cell are aggregated together prior to using the new and old counts to compute kinetic rates. To further smooth the trajectory, we performed Gaussian kernel pseudotime across 100 evenly spaced pseudotime bins, with a kernel standard deviation of around 3 bins (0.03 pseudotime value).

Because the neuronal KCl time course is non-steady state, we proxied RNA synthesis using the new RNA synthesized in the last hour. We then calculated an RNA stability index rather than estimating degradation rates or RNA half-lives. For each gene and interval [a-b] (0-1, 1-2, 2-4, and 4-6 h), the RNA stability index was calculated using pseudobulked total RNA (T) and newly synthesized-RNA (N) CPM values as (log2[(Tb+ ε)/(Ta+ ε)] - log2[(Nb+ ε)/(Na+ ε)]) / (b-a), where ε is a small pseudocount of 0.1 and was computed across 5 bootstraps. Intervals were evaluated only when Ta and Tb were at least 10 CPM and Na and Nb were at least 5 CPM. This index measures whether total RNA changes more slowly or rapidly than newly synthesized RNA. Stabilization-consistent genes were defined as those where the 2.5^th^ percentile of the bootstrapped stabilized-index was >0.5, the median total-RNA log2 fold change was <-0.5, and the median new RNA log2 fold change < -0.25. Destabilized genes were defined as those where the 97.5^th^ percentile of the bootstrapped stabilized-index was <-0.5, the median total-RNA log2 fold change was <-0.5 and the median new RNA log2 fold change was >-0.25.

### hiPSC-CM RNA stability analysis and RBP/miRNA nomination

RNA stability modules were identified by performing hierarchical clustering and determining the optimal number of clusters based on an elbow plot (n=4). For each cluster, we nominated post-transcriptional regulators by identifying RBPs that had >0.8 correlation in expression to the mean RNA half-life trajectory of the cluster and which showed enrichment in the 3’ UTR of these transcripts using MEME web server (Analysis of Motif Enrichment (AME) against the CIS_BP RNA database (DNA-encoded) using this command: ame --verbose 1 --oc . --scoring avg --method fisher --hit-lo-fraction 0.25 --evalue-report-threshold 10.0 --control --shuffle --kmer 2 <UTR FASTA file> motif_db/CISBP-RNA/Homo_sapiens.dna_encoded.meme.

For microRNA nomination, we used a custom script to identify significant enrichment for the reverse complement of each microRNA’s seed sequence. Candidate microRNAs included those that showed (1) a significant enrichment in the 3’ UTRs of each half-life cluster and (2) a correlation <-0.8 between the mean RNA half-life per cluster and the miRNA chromatin accessibility. The miRNA chromatin accessibility, which has been demonstrated to be a reliable proxy of small RNA gene expression, was used for this correlation since only polyadenylated transcripts are captured in our current scRNA-seq workflow. The chromatin accessibility of the precursor miRNA with 200 bp upstream and downstream flanks was used for quantification along pseudotime. We restricted our analysis to intergenic (standalone) miRNAs, which are generally transcribed as independent units from their own promoters. This avoids the regulatory ambiguity associated with intragenic miRNAs, which may be co-transcribed with their host genes or expressed from independent intronic promoters^57^.

### Identification of regulatory modules across hiPSC-CM pseudotime

To identify coordinated regulatory programs across cardiac differentiation, we integrated 100-bin pseudotime trajectories for promoter accessibility, RNA synthesis, RNA degradation, and total RNA abundance. Genes were retained if they had valid synthesis and degradation estimates in at least 25% of pseudotime bins, since these rates were only computed for genes with the new RNA CPM >2 and the total RNA CPM >5. Values were then log-transformed and centered for each gene, scaled to balance variation across modalities, and then clipped to reduce the influence of extreme values. Genes were hierarchically clustered using cosine distance and average linkage and oriented from early to late activity based on the activities across the four modalities. To obtain interpretable kinetic modules, we calculate the Spearman correlations between chromatin and synthesis, synthesis and degradation, synthesis and total RNA, and degradation and total RNA. Genes were then grouped into four modules by k-means clustering. We then focused on the kinetic modules for known congenital heart disease (CHD) genes (n=210), which were obtained from Richter et al. 2020^34^.

### Enhancer-to-gene linkage prediction

For the *in vivo* mouse dataset, we constructed gene regulatory networks using the computational method SCENIC+^28^ (v1.0a1). The inputs to SCENIC+ are ordinarily scATAC-seq and scRNA-seq datasets, which can either be from the same cells (joint multiomic) or profiled separately. Among the outputs are predicted triplet linkages between TF–enhancer (scATAC-seq peak)–target gene. In our analysis, we compared the performance of a “dual-omic” approach (total RNA and chromatin accessibility) to a “tri-omic” approach using time-resolved single-cell multiomic datasets. For tri-omic analysis, we observed overall similar performance between (1) scATAC-seq / scRNA-seq from scMultiome NT-seq and (2) scATAC-seq from scMultiome NT-seq / scRNA-seq from scNT-seq3, with better performance for the second option due to higher library complexity of scNT-seq3, which also includes cytoplasmic transcripts. We therefore include both scNT-seq3 and scMultiome NT-seq datasets together and performed SCENIC+ analysis using the non-multiome option, which identifies transcriptomic and epigenomic metacells (10 cells per metacell) for enhancer-to-gene linkage. We compared dual-omic and tri-omic approaches in terms of the number of identified TF–enhancer–gene linkages.

For the hiPSC differentiation dataset, we used scE2G (v1.2), a computational method that uses single-cell multiomic dataset to predict enhancer to gene linkages. scE2G had previously been validated against K562 CRISPR inhibition linkages and has been primarily applied within human contexts such as our hiPSC-CM differentiation dataset. Rather than using total RNA abundance, we predicted linkages using new RNA from our scMultiome NT-seq replicate to identify enhancer linkages that are linked to active transcription. We performed scE2G analysis at the cell-type level, performing this analysis for all cell types in which the pseudobulked number of new RNA was >1M (except ectoderm, for which we used ∼750K new transcripts) and the number of pseudobulked ATAC fragments per cell type was >2M, as recommended by the method developers^35^. To speed up computations without affecting performance, we subsampled all cell types to at most 5K cells.

### Congenital heart disease regulatory variant prioritization

To predict cell-type-specific, base-resolution contributions to chromatin accessibility, we used the sequence-to-function model CREsted (v1.10.0)^37^. CREsted is trained on pseudobulked chromatin accessibility signals (in bigwig format) for each cell type for an input consensus set of peaks. Using both 10x multiome and scMultiome NT-seq datasets, we trained all cell types that had more than 3 million pseudobulked raw ATAC-seq fragments, which included all cell types except for Endothelial cells and Neural tube. We used a consensus peak set of 478,967 macs3-called peaks, after removal of hg38 blacklist regions (v2), chrM and chrY peaks, and any peaks that were expressed at below 0.75 fragments per million (FPM) in any cell type.

We then imported the pseudobulked ATAC-seq bigWig files and the filtered consensus peak BED file to CREsted as an AnnData object using peak-level count targets over 1 kb target windows. Regions were then split into training, validation, and test sets randomly with 10% validation and 10% test regions. The sequences were resized to 2,114 bp to match the dilated CNN architecture, and peak values were normalized across cell types using CREsted peak normalization function (top_k_percent=0.03). We trained a dilated CNN peak-regression model with the peak_regression_count configuration. The base model was trained for up to 30 epochs with learning-rate reduction and early stopping. We continued fine-tuning the model trained on all consensus peaks on a subset of cell type-specific regions (regions filtered by Gini score) with a lower learning rate (learning_rate=1e-4). For each DNV, we extracted a 2,114 bp sequence window centered on the variant and computed cell-type-specific contribution scores using the fine-tuned model. Integrated gradients were used to visualize base-resolution contribution scores for the reference sequence and for an alternate-allele sequence generated by replacing the reference nucleotide with the alternative allele. Additionally, we calculated in silico mutagenesis scores using mutagenesis mode. For each cell type, the delta DNV effect score was defined as the difference between the alternate allele and reference allele mutagenesis scores at each position. We also clustered high-contribution seqlets derived from integrated-gradient contribution scores into motif patterns using TF-MoDISco-lite embedded in CREsted and matched the resulting motifs to known TF motifs using TOMTOM (v5.5.9).

An output of CREsted is the contribution score of each nucleotide to chromatin accessibility. For each candidate variant intersecting with an scE2G predicted linkage, we generated cell-type-specific contribution score plots and identified the in silico mutagenesis (ISM) score between the reference and alternate allele (e.g., de novo variant). A score of >5 (increased accessibility) or <-5 (decreased accessibility) for the alternate allele was used as a threshold for further investigation, as this corresponded to the top ∼5% of ISM scores. Moreover, we established that there was a significant concordance between variants with a CREsted variant effect greater than 5 and their variant effect in a massively parallel reporter assay (MPRA). We further refined the candidate regions by identifying regions with high ISM scores that either disrupted a TF binding site in the reference allele or created a de novo TF binding site in the alternate allele. TF motifs were mapped to regions of high contribution using tfmodisco-lite and tangermeme^58^ against the SCENIC+ TF motif database and manually confirmed against the JASPAR PWMs.

### Availability of data and materials

The raw and processed data generated in this study are available in the Gene Expression Omnibus (GEO), under accessions GSE337873 (method development and benchmarking dataset), GSE337738 (neuronal stimulation and in vivo mouse brain), and GSE337544 (human cardiac differentiation). All code used for analysis in this study are provided in Github (https://github.com/wgao688/Time_resolved_single_cell_multiomics) under the MIT license.

## Authors’ contributions

W.G., Q.Q., and D.L. performed method development, benchmarking, and optimization experiments on the Drop-seq, 10x Genomics, and PIP-seq platforms. W.G. performed the computational analyses. Q.Q. performed Drop-seq based scNT-seq2 experiments for P7 brains. J.C., K.M, S.T, and W.Y. assisted with generation of hiPSCs by reprogramming peripheral blood mononuclear cells using a Sendai virus. F.L. performed the in vitro human cardiac differentiation protocol and worked with D.L. to generate scNT-seq3/scMultiome NT-seq datasets. J.L. prepared in vivo mouse brain samples. Y.L. performed sequence-to-function analyses, with assistance from W.G. H.Z. assisted with RNA kinetics computational analyses. H.W. conceived and supervised this project, with support from J.S., S.T., K.M., G.M, H.S., and W.Y. W.G. and H.W. wrote the manuscript, with contributions from all authors.

