## Supplemental Figures for "Scalable time-resolved single-cell multiomics simultaneously profiles chromatin state, newly synthesized and steady-state transcriptomes"

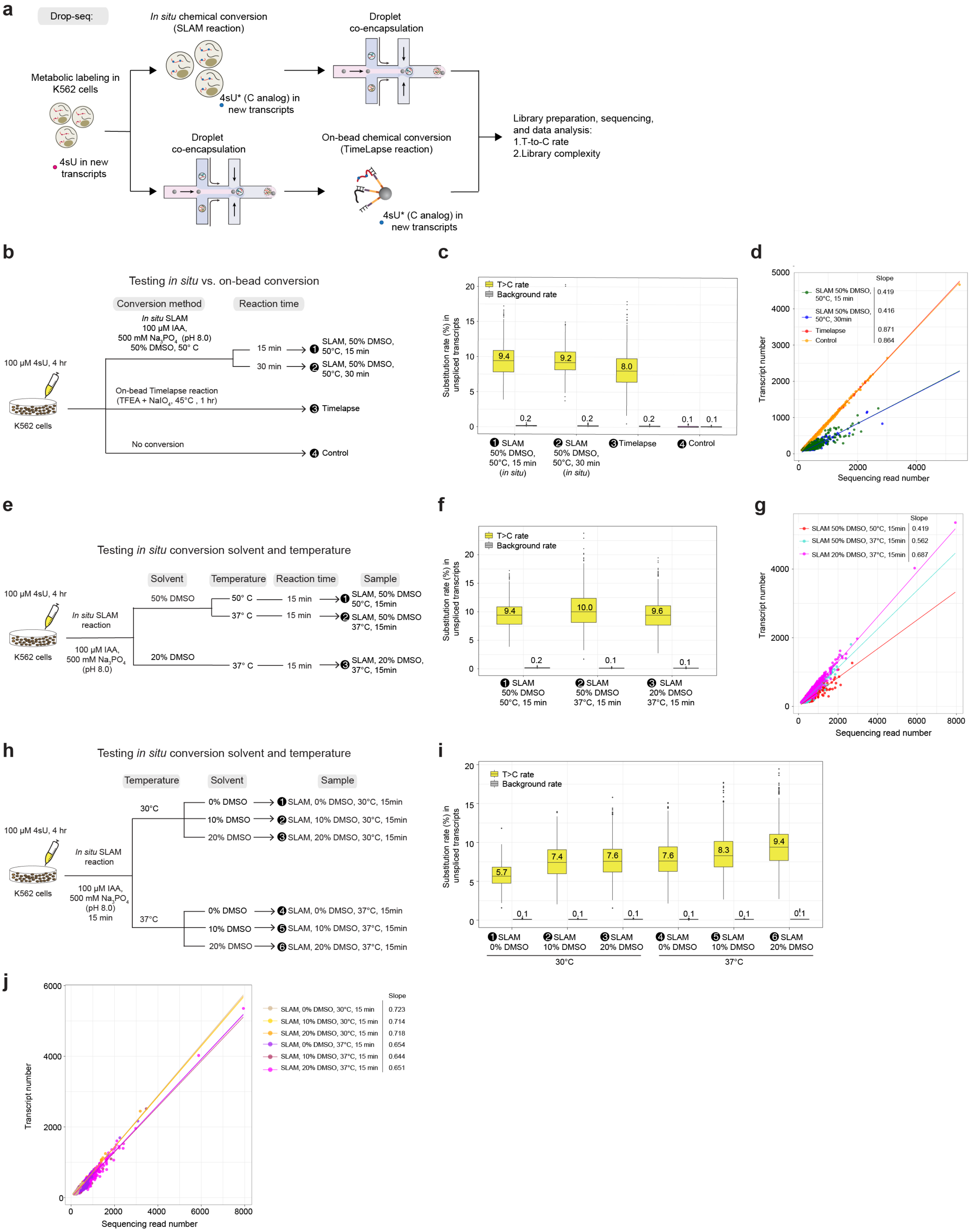

a
Drop-seq:
Metabolic labeling in K562 cells
4sU in new transcripts
In situ chemical conversion (SLAM reaction)
4sU* (C analog) in new transcripts
Droplet co-encapsulation
Droplet co-encapsulation
On-bead chemical conversion (TimeLapse reaction)
4sU* (C analog) in new transcripts
Library preparation, sequencing, and data analysis:
1.T-to-C rate
2.Library complexity

b
Testing in situ vs. on-bead conversion
Conversion method
Reaction time
100 µM 4sU, 4 hr
K562 cells
In situ SLAM
100 µM IAA,
500 mM $Na_3PO_4$ (pH 8.0)
50% DMSO, 50° C
15 min
30 min
❶ SLAM, 50% DMSO, 50°C, 15 min
❷ SLAM, 50% DMSO, 50°C, 30 min
On-bead Timelapse reaction
(TFEA + $NaIO_4$, 45°C , 1 hr)
❸ Timelapse
No conversion
❹ Control

c
Substitution rate (%) in unspliced transcripts
20
15
10
5
0
T>C rate
Background rate
9.4
0.2
9.2
0.2
8.0
0.2
0.1
0.1
❶ SLAM 50% DMSO, 50°C, 15 min (in situ)
❷ SLAM 50% DMSO, 50°C, 30 min (in situ)
❸ Timelapse
❹ Control

d
Transcript number
5000
4000
3000
2000
1000
0
Slope
SLAM 50% DMSO, 50°C, 15 min 0.419
SLAM 50% DMSO, 50°C, 30min 0.416
Timelapse 0.871
Control 0.864
0
2000
4000
Sequencing read number

e
Testing in situ conversion solvent and temperature
Solvent
Temperature
Reaction time
Sample
100 µM 4sU, 4 hr
K562 cells
In situ SLAM reaction
100 µM IAA,
500 mM $Na_3PO_4$
(pH 8.0)
50% DMSO
50° C
15 min
❶ SLAM, 50% DMSO 50°C, 15min
37° C
15 min
❷ SLAM, 50% DMSO 37°C, 15min
20% DMSO
37° C
15 min
❸ SLAM, 20% DMSO, 37°C, 15min

f
Substitution rate (%) in unspliced transcripts
20
15
10
5
0
T>C rate
Background rate
9.4
0.2
10.0
0.1
9.6
0.1
❶ SLAM 50% DMSO 50°C, 15 min
❷ SLAM 50% DMSO 37°C, 15 min
❸ SLAM 20% DMSO 37°C, 15 min

g
Transcript number
4000
2000
0
Slope
SLAM 50% DMSO, 50°C, 15min 0.419
SLAM 50% DMSO, 37°C, 15min 0.562
SLAM 20% DMSO, 37°C, 15min 0.687
0
2000
4000
6000
8000
Sequencing read number

h
Testing in situ conversion solvent and temperature
Temperature
Solvent
Sample
100 µM 4sU, 4 hr
K562 cells
In situ SLAM reaction
100 µM IAA,
500 mM $Na_3PO_4$
(pH 8.0)
15 min
30°C
0% DMSO
❶ SLAM, 0% DMSO, 30°C, 15min
10% DMSO
❷ SLAM, 10% DMSO, 30°C, 15min
20% DMSO
❸ SLAM, 20% DMSO, 30°C, 15min
37°C
0% DMSO
❹ SLAM, 0% DMSO, 37°C, 15min
10% DMSO
❺ SLAM, 10% DMSO, 37°C, 15min
20% DMSO
❻ SLAM, 20% DMSO, 37°C, 15min

i
Substitution rate (%) in unspliced transcripts
20
15
10
5
0
T>C rate
Background rate
5.7
0.1
7.4
0.1
7.6
0.1
7.6
0.1
8.3
0.1
9.4
0.1
❶ SLAM 0% DMSO
❷ SLAM 10% DMSO
❸ SLAM 20% DMSO
30°C
❹ SLAM 0% DMSO
❺ SLAM 10% DMSO
❻ SLAM 20% DMSO
37°C

j
Transcript number
6000
4000
2000
0
Slope
SLAM, 0% DMSO, 30°C, 15 min 0.723
SLAM, 10% DMSO, 30°C, 15 min 0.714
SLAM, 20% DMSO, 30°C, 15 min 0.718
SLAM, 0% DMSO, 37°C, 15 min 0.654
SLAM, 10% DMSO, 37°C, 15 min 0.644
SLAM, 20% DMSO, 37°C, 15 min 0.651
0
2000
4000
6000
8000
Sequencing read number

**Supplemental Figure 1: Optimization of in situ SLAM chemical conversion reaction using the Drop-seq microfluidics platform.** (a) Overview of the experimental workflow for in situ chemical conversion optimization. The same batch of 4sU-labeled K562 cells was subjected to different chemical conversion conditions. The on-bead TimeLapse chemical conversion reaction (scNT-seq2) was employed using the same batch of input cells as a control for in situ SLAM chemical conversion. (b) Comparison of in situ chemical conversion, which uses the SLAM chemistry, to on-bead chemical conversion using the TimeLapse chemistry (as performed in scNT-seq2[1,2]), and a control condition (“control”) without chemical conversion. (c) T>C conversion rates for unspliced transcripts compared to other dinucleotide substitutions that represent a background conversion rate. (d) Library complexities (number of UMIs as a function of number of sequenced reads) across conditions. (e) Further optimization of in situ SLAM reaction, testing lower solvent compositions (20% DMSO vs. 50% DMSO) and lower temperature (50°C vs 37°C). (f) T>C and background conversion rates of unspliced transcripts for conditions in (e). (g) Library complexity across conditions in (e). (h) Further optimization of in situ SLAM reactions, testing even lower % DMSO (0%, 10%, 20%) and lower temperature (37°C vs 30°C). (i) T>C and background conversion rates of unspliced transcripts for conditions in (h). (j) Library complexity across conditions in (h).

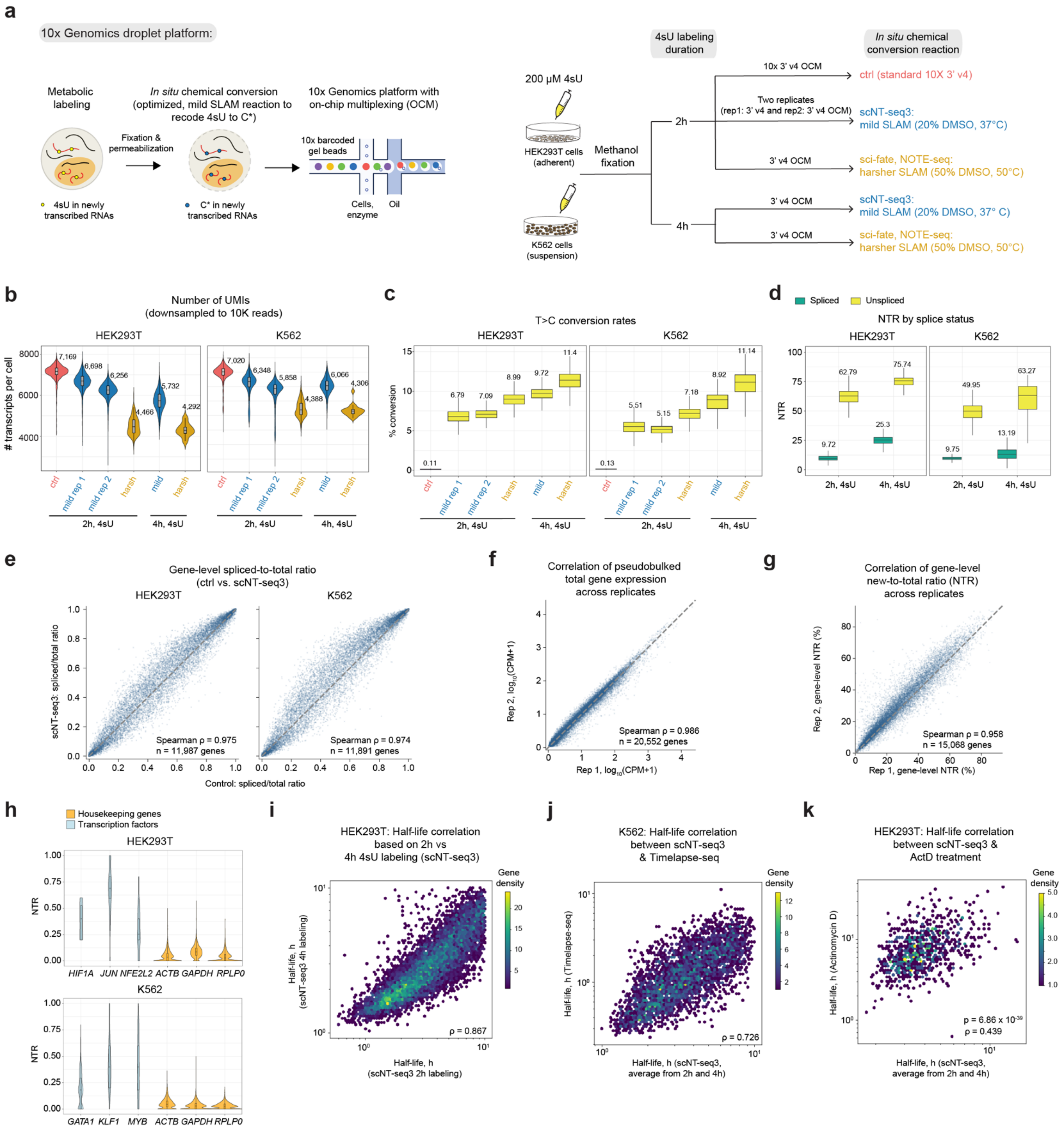


**Supplemental Figure 2: Testing in situ SLAM chemical recoding reactions using the 10x Genomics microfluidics platform.** (a) After optimization of in situ SLAM chemical conversion reaction in Drop-seq, we performed testing on the 10x Genomics 3’ v4 technology. Both HEK293T (adherent) and K562 (suspension) cells were labeled for either 2 or 4 hours with 4sU. Chemical conversion of the 4sU was performed using either the “mild SLAM” conditions (37 °C, 20% DMSO) or the harsher SLAM reaction conditions (50 °C, 50% DMSO, matching the chemical conversion parameters used in sci-fate and NOTE-seq in methanol-fixed cells) and compared to an untreated control. (b) Library complexity, as visualized by downsampling the number of reads per cell to 10K. (c) T>C conversion rates for unspliced transcripts across conditions tested in (a). (d) New-to-total ratios of transcripts based on splicing status. (e) Gene-level correlations of spliced-to-total transcript ratios between SLAM-treated and control HEK293T and K562 cells. (f) Correlation of pseudobulked total gene expression across “mild SLAM” replicates. (g) Correlation of mean gene-level new transcript to total transcript ratio (NTR) across “mild SLAM” replicates. (h) New-to-total (NTR) ratios across transcription factors and housekeeping genes. Each data point corresponds to a cell with at least 5 total transcripts for the gene. (i) Correlation between RNA half-lives calculated using the pseudobulked NTR for K562 cells from scNT-seq3, labeled with either 2 or 4 h 4sU. (j) Correlation between RNA half-lives calculated from scNT-seq3 and RNA half-lives from bulk TimeLapse-seq[3]. (k) Correlation between half-lives of genes identified using scNT-seq3 in HEK293T versus a half-life dataset that treated HEK293T cells for 0, 1, 3, and 6 hours of Actinomycin D, which inhibits transcriptional synthesis[4].

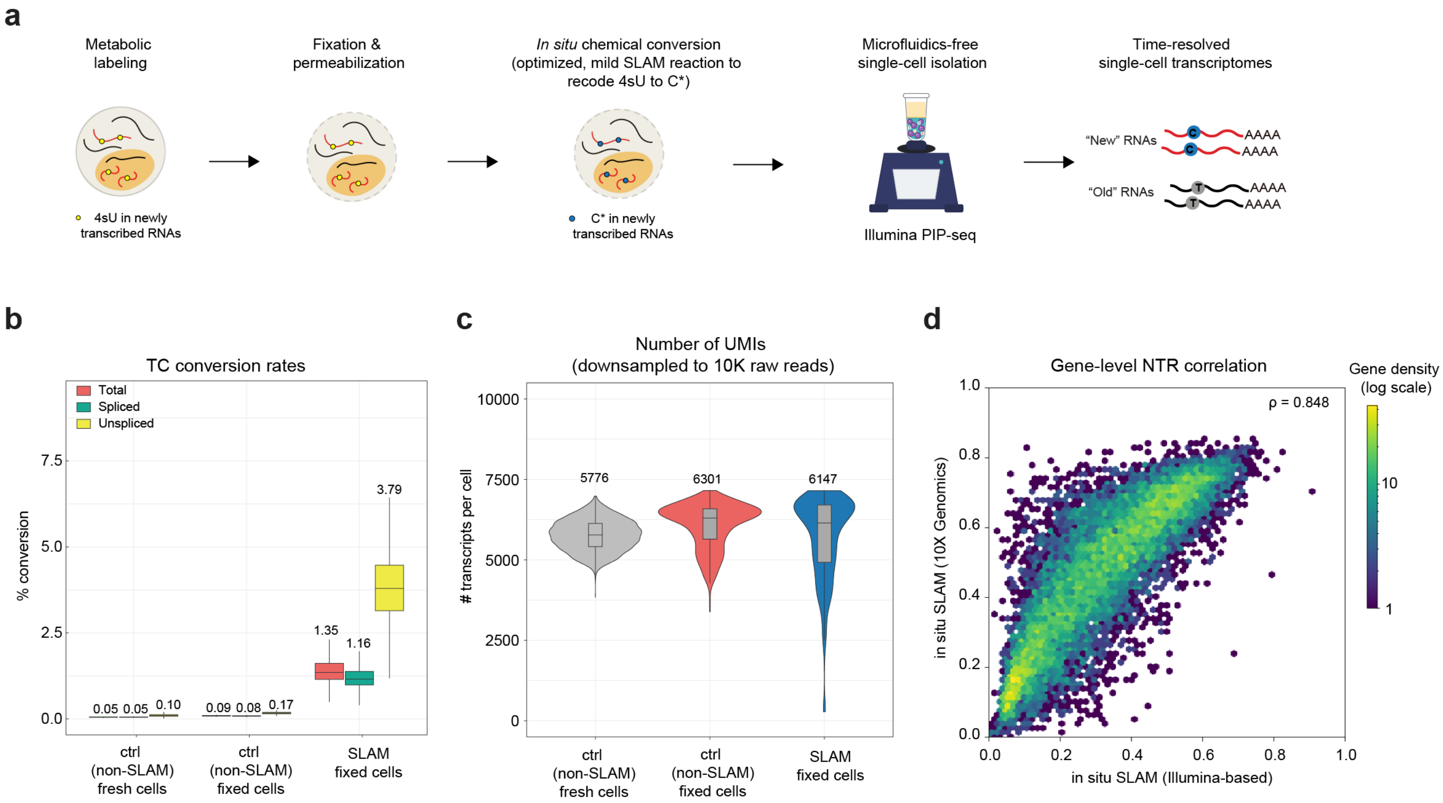


**Supplemental Figure 3: In situ SLAM within Illumina single-cell PIP-seq workflow.** (a) Diagram of time-resolved Illumina PIP-seq based single-cell workflow using in situ SLAM reaction. Differences to the 10x Genomics based method include DSP-methanol fixation (instead of methanol fixation) and microfluidics-free single-cell isolation, performed by capturing single cells into droplets by vortexing. (b) T>C conversion rates for K562 cells across the fresh untreated, fixed untreated, and fixed SLAM-treated conditions. (c) RNA library complexity, with downsampling of the number of reads per cell to 10K raw reads. (d) Correlation of new-to-total ratios between scNT-seq3 (10x-based) and Illumina-based time-resolved technologies.

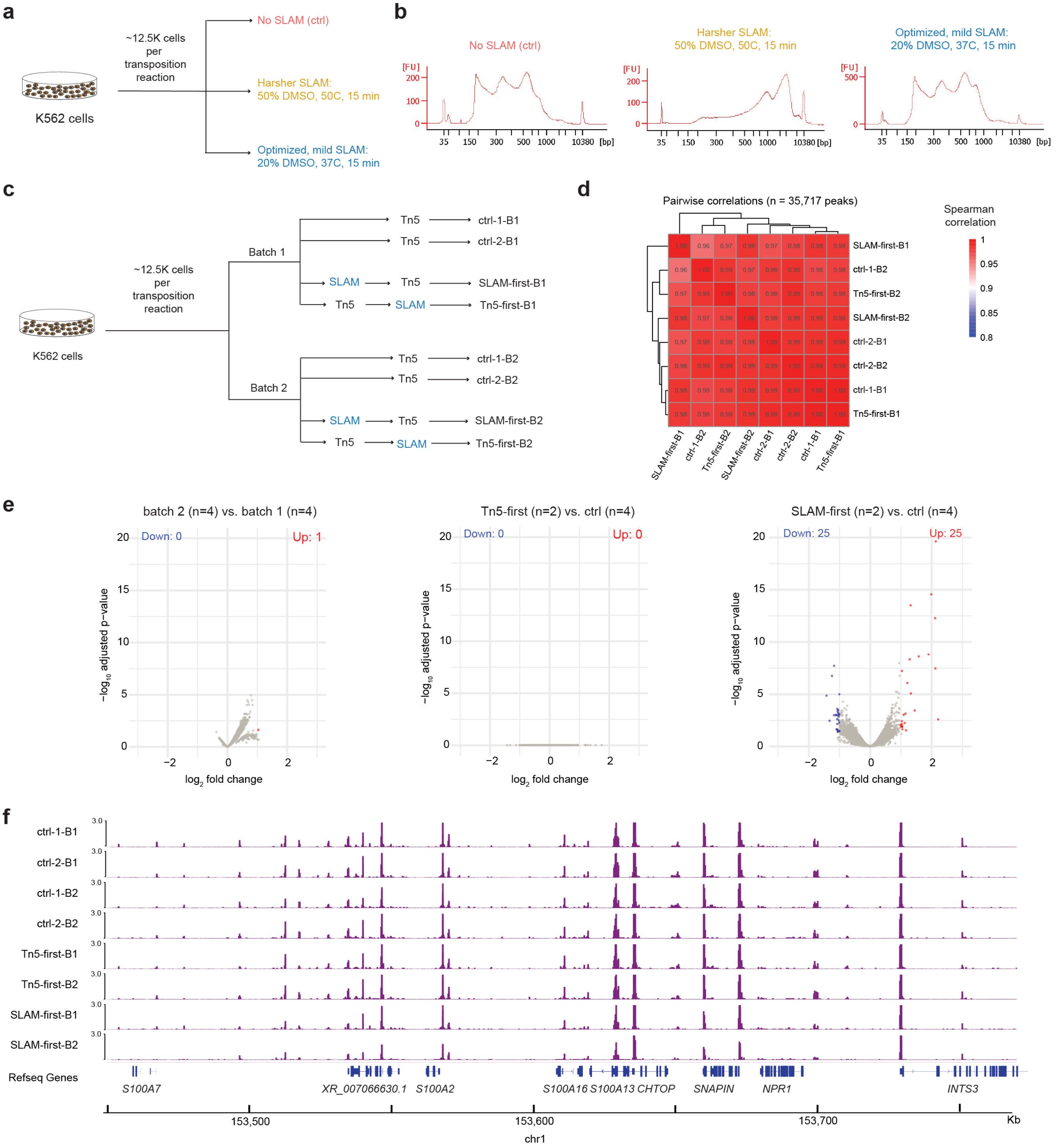



**Supplemental Figure 4: Compatibility of in situ SLAM reaction with Tn5 transposition.** (a) We tested the effect of SLAM reactions based on described protocols in the literature and our modified SLAM reaction. (b) Bioanalyzer traces, showing the fragment size distribution of DNA libraries from Tn5 transposed DNA after different SLAM conditions. High-quality ATAC libraries demonstrate nucleosomal periodicity, seen in ctrl and optimized mild SLAM conditions. (c) To test whether the optimized mild SLAM reaction is compatible with Tn5 reaction, we transposed 12.5K K562 cells in bulk, comparing either a Tn5→SLAM (“Tn5-first”) or SLAM→Tn5 (“SLAM-first”) approach with non-SLAM treated controls (at least 2 replicates per condition). (d) Heatmap showing pairwise Spearman correlations of overall chromatin accessibility using intersecting peaks (n= 35,717)

across all samples. (e) Volcano plots visualizing differentially accessible regions (DARs), as computed using DESeq2. We assessed if there are DARs with respect to batch and SLAM treatment. Significant peaks have $|\log_2 \text{ fold change}| > 1$ and adjusted p-value $< 0.05$. (f) Genome browser view of chromatin accessibility for a representative genomic region for all bulk ATAC-seq conditions tested in (c).

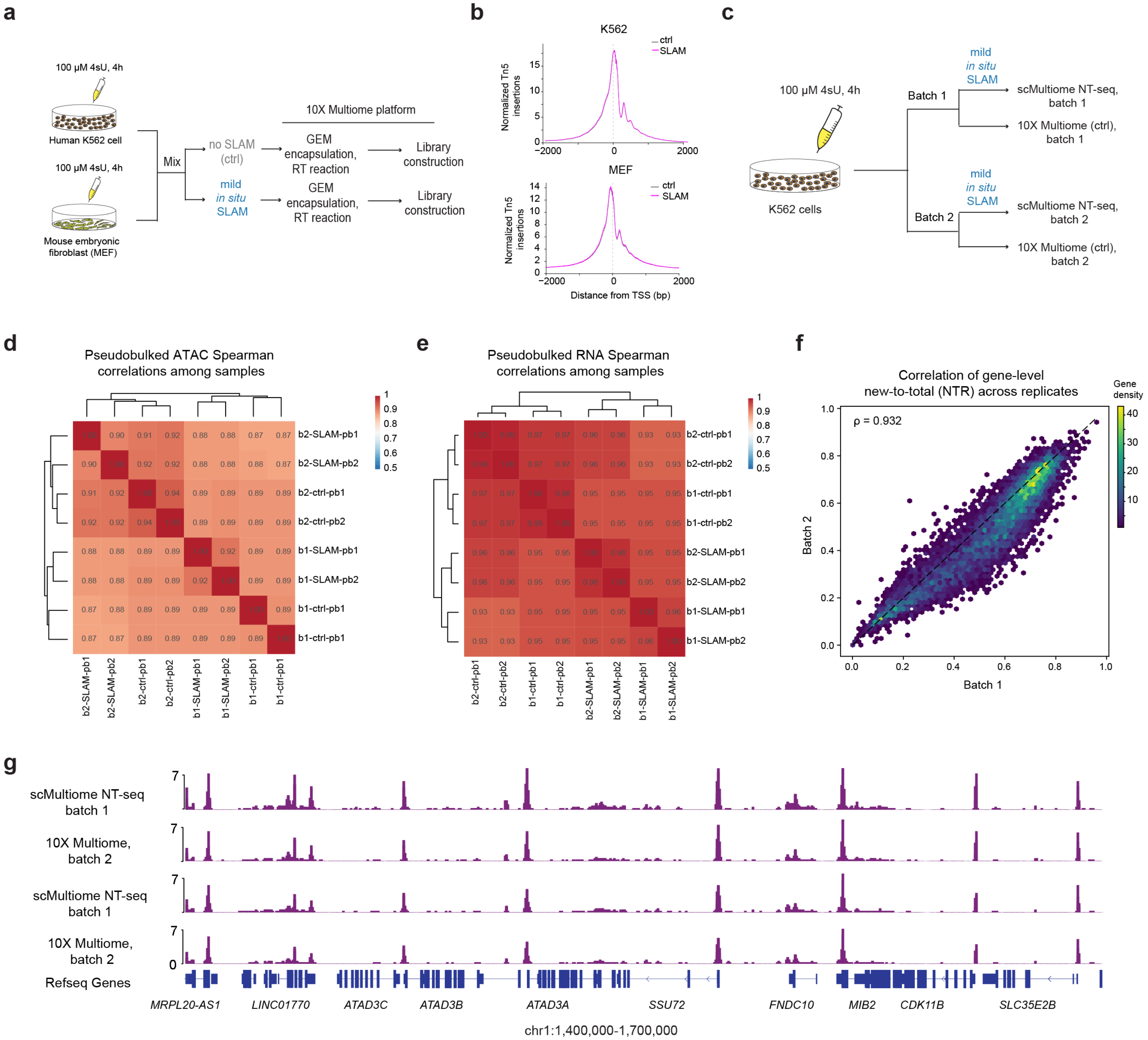


**Supplemental Figure 5: Correlation of scMultiome NT-seq across replicates.** (a) Experimental design for K562-MEF scMultiome NT-seq species mixing experiment. (b) TSS enrichment plots for ctrl and SLAM-treated conditions. (c) To test the replicability of scMultiome NT-seq (mild *in situ* SLAM) and compare it against 10x Multiome (no SLAM treatment), we performed both assays in two separate batches of K562 cells, generated around 3 months apart. (d) ATAC Spearman correlations across runs, with two evenly sized pseudobulks per sample to demonstrate the within-sample variability. (e) RNA Spearman correlations across runs, with two evenly sized pseudobulks per sample. (f) Gene-level correlations in the gene new-to-total (NTR) transcript proportions between the scMultiome NT-seq replicates in each batch. (g) Genome browser view of pseudobulked chromatin accessibility for each batch, displaying a representative genomic region (hg38).

**a**

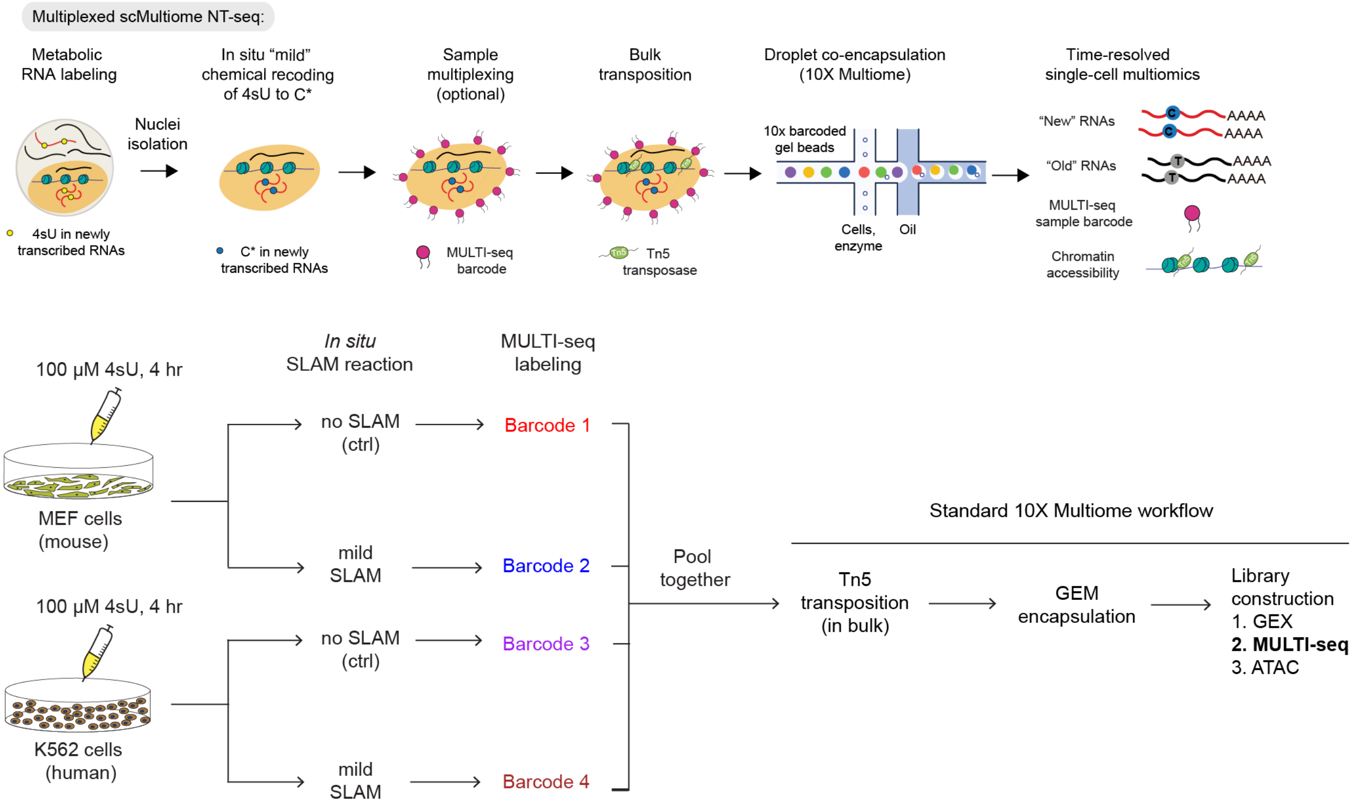


**b**

| Barcode | Intended labeled cells | Expected % human transcripts | Expected T>C conversion rate |
| --- | --- | --- | --- |
| 1 | MEF ctrl | Low | Low |
| 2 | MEF SLAM | Low | **High** |
| 3 | K562 ctrl | **High** | Low |
| 4 | K562 SLAM | **High** | **High** |

**c**

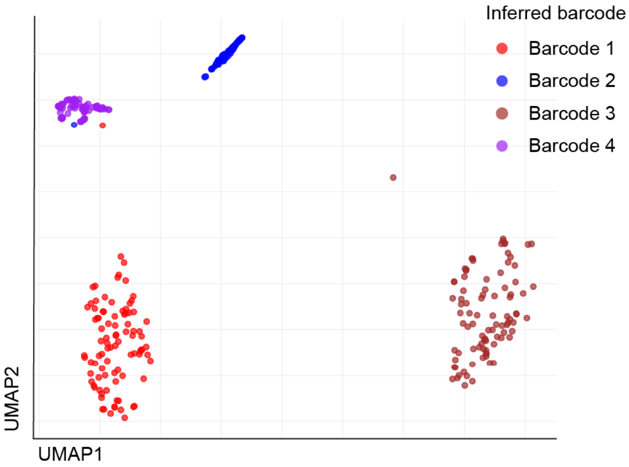


**d**

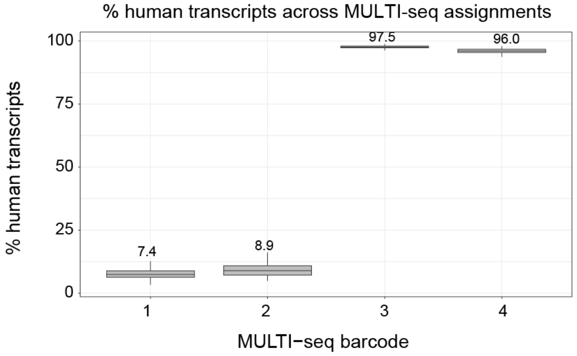


**e**

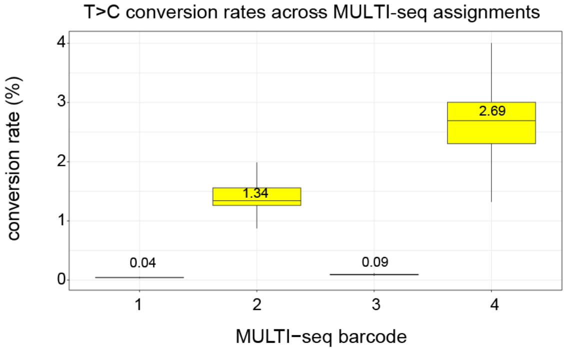


S**upplemental Figure 6: 10x Multiome compatibility with MULTI-seq.** (a) To test the compatibility of MULTI-seq[5] with 10x Multiome, we performed a species-mixing experiment. Mouse embryonic fibroblasts (MEF) and K562 human cells were labeled with 100 µM 4sU for 4 h. MEF and K562 cells were each divided into two groups, with one group undergoing the “mild SLAM” reaction to recode 4sU as a T>C substitution. This resulted in four conditions: MEF-ctrl (non-SLAM), MEF-SLAM, K562-ctrl, and K562-SLAM. These groups were each labeled with a distinct MULTI-seq lipid oligo and then pooled together. The rest of the workflow followed the 10x Multiome protocol, except for additional steps to generate the MULTI-seq barcode libraries (see protocol). (b) Table showing the expected outcomes for each barcode based on % human transcripts and T>C rate. For example, if the MULTI-seq labeling is successful, MEF-ctrl cells are expected to be labeled with barcode 1 and have low mapping rate to the human genome (high to mouse genome) and a low T>C conversion rate. (c) UMAP in terms of barcode counts from the MULTI-seq library. Cells clearly segregate into distinct clusters based on barcode identity, indicating that MULTI-seq labeling was successful. (d) Percentage of human transcripts based on the inferred MULTI-seq assignments for each cell. As expected, cells labeled with MULTI-seq barcodes 1 and 2, which label MEF cells, have low % human transcripts, while cells labeled with MULTI-seq barcodes 3 and 4, which label K562 cells, have high % human transcripts. (e) T>C conversion rates based on the inferred MULTI-seq assignments for each cell. As expected, cells labeled with MULTI-seq barcodes 2 and 4 have higher T>C conversion rates, since they correspond to cells that underwent the “mild” SLAM reaction.

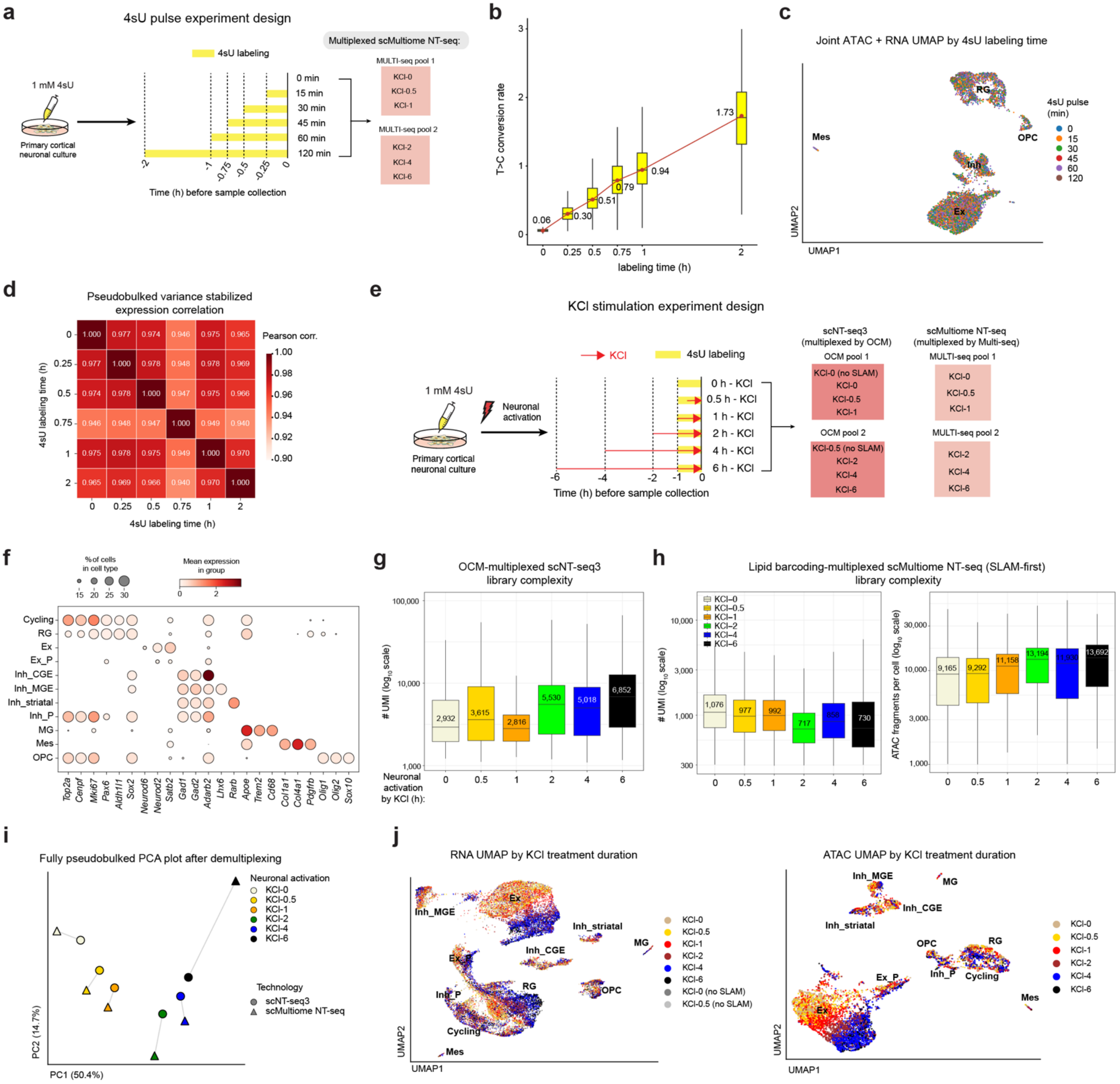


**Supplemental Figure 7: Neuronal activation quality control and cell type annotation**. (a) To determine the optimal 4sU labeling duration that maximizes conversion efficiency without resulting in significant cytotoxicity, we performed an experiment to test different labeling durations of 1 mM 4sU in cortical neurons: 0, 0.25, 0.5, 0.75, 1, and 2 hours. These six conditions were then pooled together using the MULTI-seq multiplexing workflow implemented within scMultiome NT-seq. (b) T>C conversion rates observed across demultiplexed conditions. As expected, there is a linear relationship between labeling time and T>C conversion rates in cortical cells. (c) Joint ATAC and RNA UMAP of cells obtained in this labeling experiment, colored by the 4sU pulse duration. (d) Pseudobulked (n=2 per condition) Pearson correlation for excitatory neurons within each condition. The 0.75 timepoint was the strongest outlier due to fewer cells per pseudobulk (n=102) compared to other conditions which had at least 250 cells per pseudobulk. (e) Experimental design for KCl stimulation experiment. Due to the high number of conditions, on-chip multiplexing was performed for scNT-seq3 dataset generation (n=8 conditions), with two conditions that did not undergo the *in situ* SLAM reaction (ctrl). For scMultiome NT-seq, we used 3 MULTI-seq barcodes to label samples and split across two 10x Multiome channels for a total of 6 barcoded samples across two 10x Multiome channels. (f) Marker gene expression for integrated scNT-seq3 and scMultiome NT-seq datasets in (e). (g) scNT-seq3 RNA library complexity across KCl stimulation timepoints. (h) scMultiome NT-seq RNA and ATAC library complexity across KCl stimulation timepoints, respectively. (i) Fully pseudobulked PCA plot for ATAC and RNA modality of scNT-seq3 and scMultiome NT-seq. (j) Neuronal stimulation single-cell RNA-seq (left) and ATAC-seq (right) UMAP, respectively, colored by KCl stimulation time.

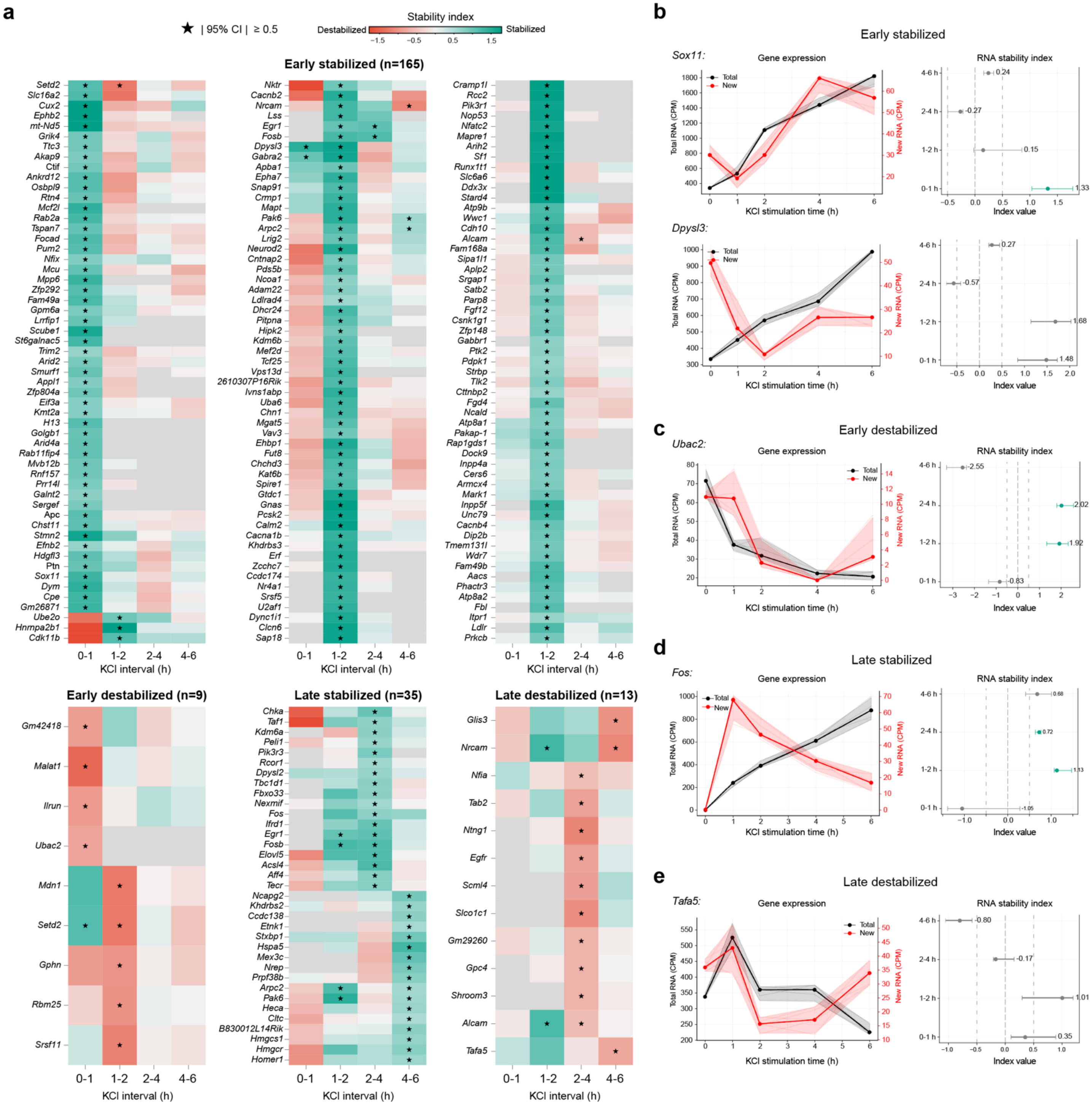


**Supplemental Figure 8: Neuronal activation RNA stability analysis**. (a) An RNA stability index was calculated for each gene and each KCl interval (0-1 h, 1-2 h, 2-4 h, 4-6 h). Stabilization events were defined based on the RNA stability index metric (Methods) as those with a value >0.5 after accounting for variability across 5 bootstraps. RNA destabilization events were defined as those with RNA stability index metric < -0.5 across bootstraps. (b) Example of two early stabilized genes. (c) Example of an early destabilized gene. (d) Example of a late stabilized gene. (e) Example of a late destabilized gene.

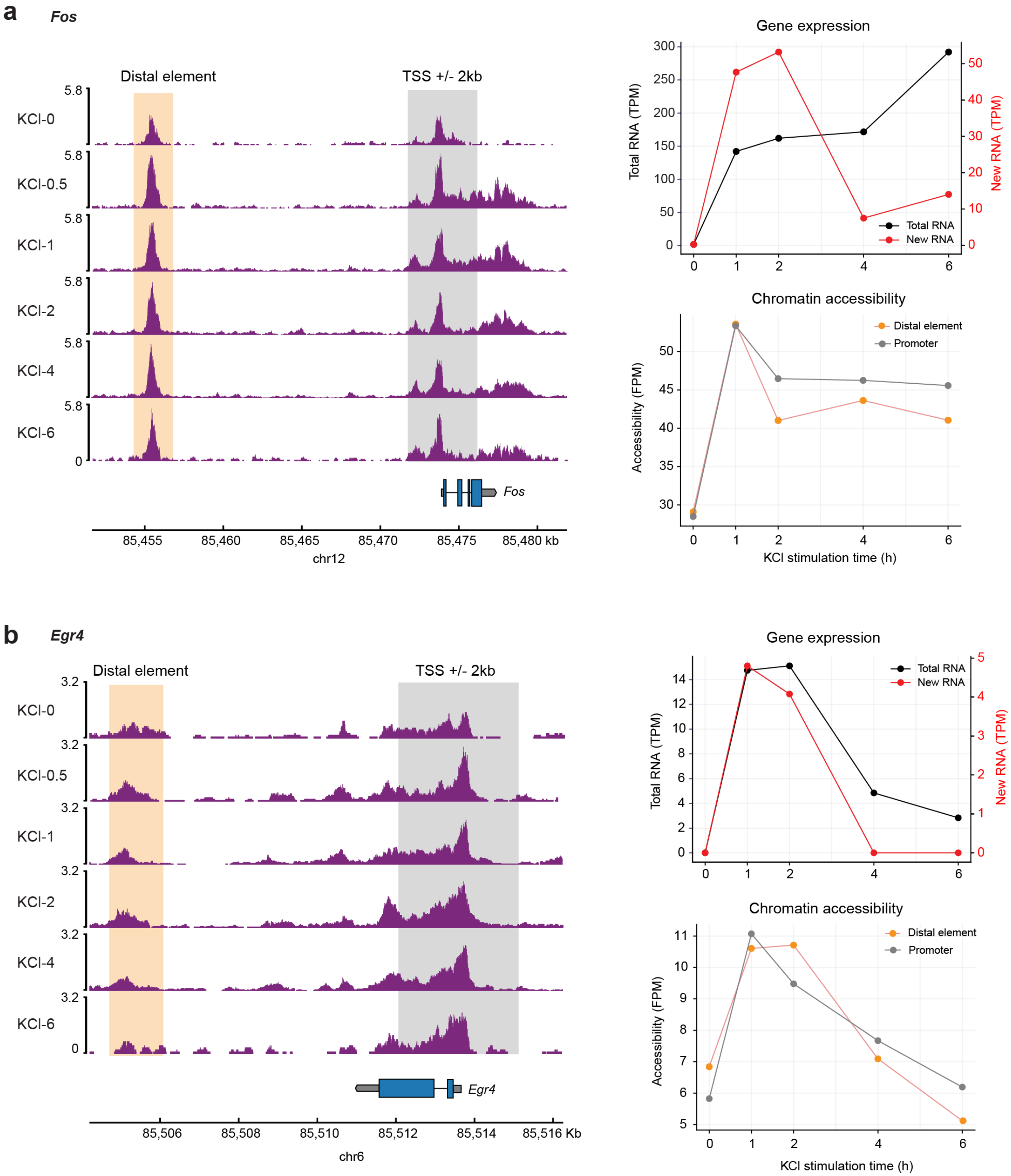


**Supplemental Figure 9: Enhancer and promoter accessibility for immediate early genes.** (a) Enhancer (distal element) and promoter accessibility are displayed for *Fos*. Both elements peak in accessibility at hours 1-2 of KCl stimulation, correlating well with new RNA and total RNA. (b) Enhancer (distal element) and promoter accessibility are displayed for *Egr4*. Both elements reach the highest accessibility at hour 1 of KCl stimulation, correlating better with new RNA than total RNA.

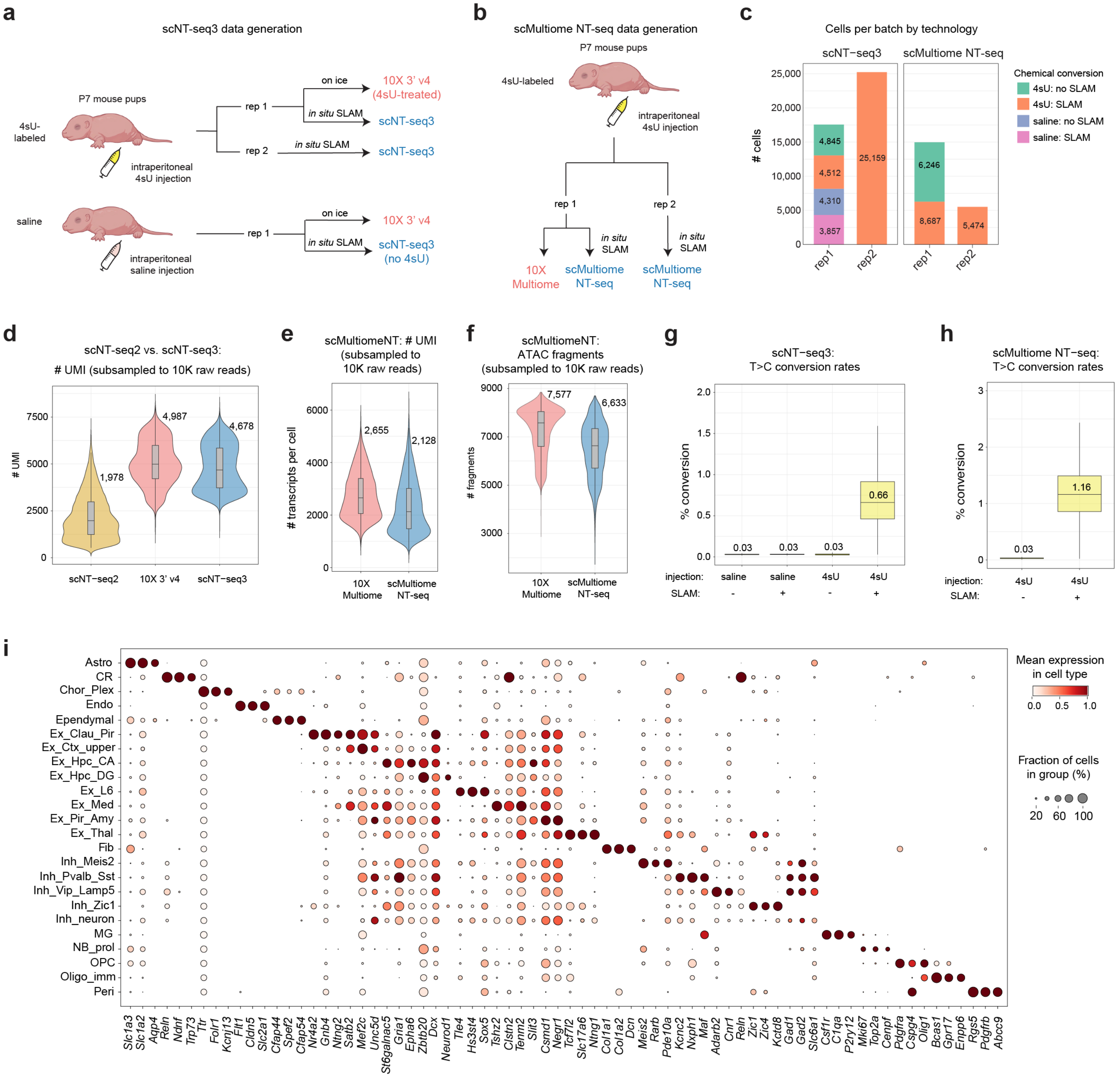


**Supplemental Figure 10: Time-resolved multimodal analysis of maturing mouse postnatal brains in vivo.** (a-b) Biological replicates used for scNT-seq3 and scMultiome NT-seq data generation, respectively. Some biological replicates were labeled with 4sU or saline (negative control). During the single-cell workflow, some conditions were treated with the in situ SLAM reaction to chemically recode 4sU into a T>C substitution. (c) Number of cells/nuclei per sample. (d) Comparison of scNT-seq2 and scNT-seq3 RNA library complexity when downsampled to 10K raw reads. (e) Comparison of scMultiome NT-seq vs. standard 10x Multiome RNA library complexity, downsampled to 10K raw reads. (f) Comparison of scMultiome NT-seq vs. standard 10x Multiome ATAC library complexity, downsampled to 10K raw reads. (g) T>C conversion rates across scNT-seq3 datasets. Only mice with 4sU injection followed by in situ chemical conversion have T>C conversion rates above background error rates. (h) T>C conversion rates for standard Multiome (no chemical conversion) and scMultiome NT-seq. (i) Dotplot displays top marker genes used in the cell type annotation of the RNA modality of the integrated scNT-seq2, scNT-seq3, scMultiome NT-seq datasets. To assist with cell type annotation, scNT-seq2 and scNT-seq3 were mapped to a reference dataset, a postnatal day 56 (P56) mouse brain snRNA-seq dataset generated from the cell2location paper[6]. Most of the major cell types are present in our P7 mouse brain scNT-seq2, scNT-seq3, and scMultiome NT-seq datasets. Most notably, the mature oligodendrocyte population is much less prominent in our P7 datasets, as expected due to later maturation of oligodendrocytes[7]. Using the most prevalent cell types from the reference annotation, each Leiden cluster (resolution = 0.5) was annotated using the top 50 marker genes.

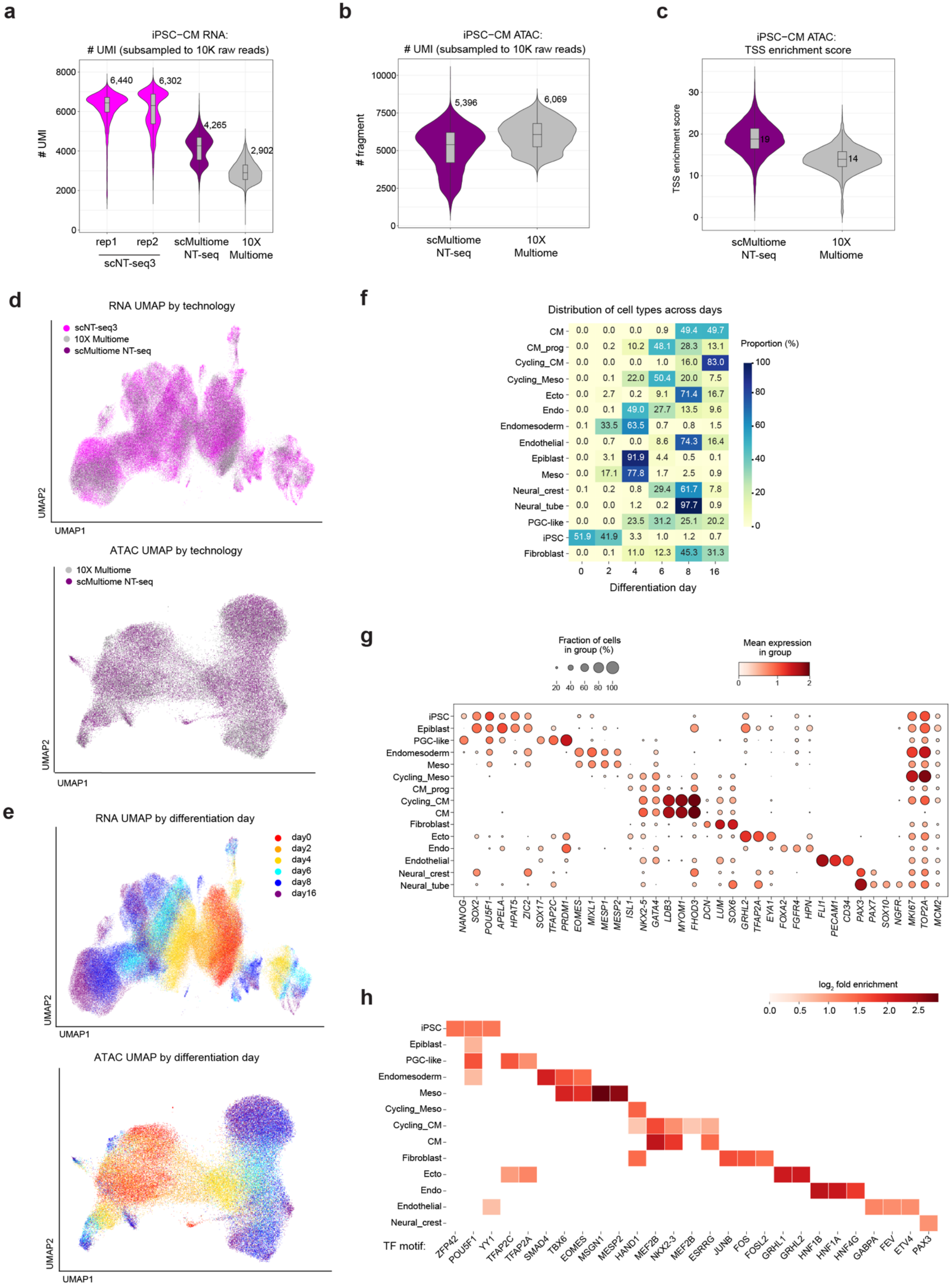

a
iPSC−CM RNA:
### UMI (subsampled to 10K raw reads)
### UMI
8000
6000
4000
2000
0
6,440
6,302
4,265
2,902
rep1
rep2
scNT-seq3
scMultiome NT-seq
10X Multiome
b
iPSC−CM ATAC:
### UMI (subsampled to 10K raw reads)
### fragment
10000
7500
5000
2500
0
5,396
6,069
scMultiome NT-seq
10X Multiome
c
iPSC−CM ATAC:
TSS enrichment score
TSS enrichment score
30
20
10
0
19
14
scMultiome NT-seq
10X Multiome
d
RNA UMAP by technology
scNT-seq3
10X Multiome
scMultiome NT-seq
UMAP2
UMAP1
ATAC UMAP by technology
10X Multiome
scMultiome NT-seq
UMAP2
UMAP1
e
RNA UMAP by differentiation day
day0
day2
day4
day6
day8
day16
UMAP2
UMAP1
ATAC UMAP by differentiation day
UMAP2
UMAP1
f
Distribution of cell types across days
CM 0.0 0.0 0.0 0.9 49.4 49.7
CM_prog 0.0 0.2 10.2 48.1 28.3 13.1
Cycling_CM 0.0 0.0 0.0 1.0 16.0 83.0
Cycling_Meso 0.0 0.1 22.0 50.4 20.0 7.5
Ecto 0.0 2.7 0.2 9.1 71.4 16.7
Endo 0.0 0.1 49.0 27.7 13.5 9.6
Endomesoderm 0.1 33.5 63.5 0.7 0.8 1.5
Endothelial 0.0 0.7 0.0 8.6 74.3 16.4
Epiblast 0.0 3.1 91.9 4.4 0.5 0.1
Meso 0.0 17.1 77.8 1.7 2.5 0.9
Neural_crest 0.1 0.2 0.8 29.4 61.7 7.8
Neural_tube 0.0 0.0 1.2 0.2 97.7 0.9
PGC-like 0.0 0.0 23.5 31.2 25.1 20.2
iPSC 51.9 41.9 3.3 1.0 1.2 0.7
Fibroblast 0.0 0.1 11.0 12.3 45.3 31.3
0 2 4 6 8 16
Differentiation day
Proportion (%)
100
80
60
40
20
0
g
Fraction of cells in group (%)
20 40 60 80 100
Mean expression in group
0 1 2
iPSC
Epiblast
PGC-like
Endomesoderm
Meso
Cycling_Meso
CM_prog
Cycling_CM
CM
Fibroblast
Ecto
Endo
Endothelial
Neural_crest
Neural_tube
NANOG
SOX2
POU5F1
APELA
HPAT5
ZIC2
SOX17
TFAP2C
PRDM1
EOMES
MIXL1
MESP1
MESP2
ISL1
NKX2-5
GATA4
LDB3
MYOM1
FHOD3
DCN
LUM
SOX6
GRHL2
TFAP2A
EYA1
FOXA2
FGFR4
HPN
FLI1
PECAM1
CD34
PAX3
PAX7
SOX10
NGFR
MKI67
TOP2A
MCM2
h
$log_2$ fold enrichment
0.0 0.5 1.0 1.5 2.0 2.5
iPSC
Epiblast
PGC-like
Endomesoderm
Meso
Cycling_Meso
Cycling_CM
CM
Fibroblast
Ecto
Endo
Endothelial
Neural_crest
TF motif:
ZFP42
POU5F1
YY1
TFAP2C
TFAP2A
SMAD4
TBX6
EOMES
MSGN1
MESP2
HAND1
MEF2B
NKX2-3
MEF2B
ESRRG
JUNB
FOS
FOSL2
GRHL1
GRHL2
HNF1B
HNF1A
HNF4G
GABPA
FEV
ETV4
PAX3

**Supplemental Figure 11: Cardiac differentiation quality control and cell type annotation.** (a) RNA library complexity (subsampled to 10K raw reads) across two batches of scNT-seq3 and one batch each of scMultiome NT-seq and standard 10x Multiome is shown for day 2 samples. (b) ATAC library complexity (subsampled to 10K raw reads) is shown between scMultiome NT-seq and standard 10x Multiome for day 2 samples. (c) ATAC transcription start site (TSS) enrichment score is shown between scMultiome NT-seq and standard 10x Multiome for day 2 samples. (d) RNA and ATAC UMAP, with cells colored by technology. (e) RNA and ATAC UMAP, with cells colored by differentiation day. (f) Distribution of cell types according to differentiation day. (g) RNA dotplot displaying marker genes for each cell type. (h) Top 3 literature-supported TF motif enrichments in accessible chromatin regions per cell type.

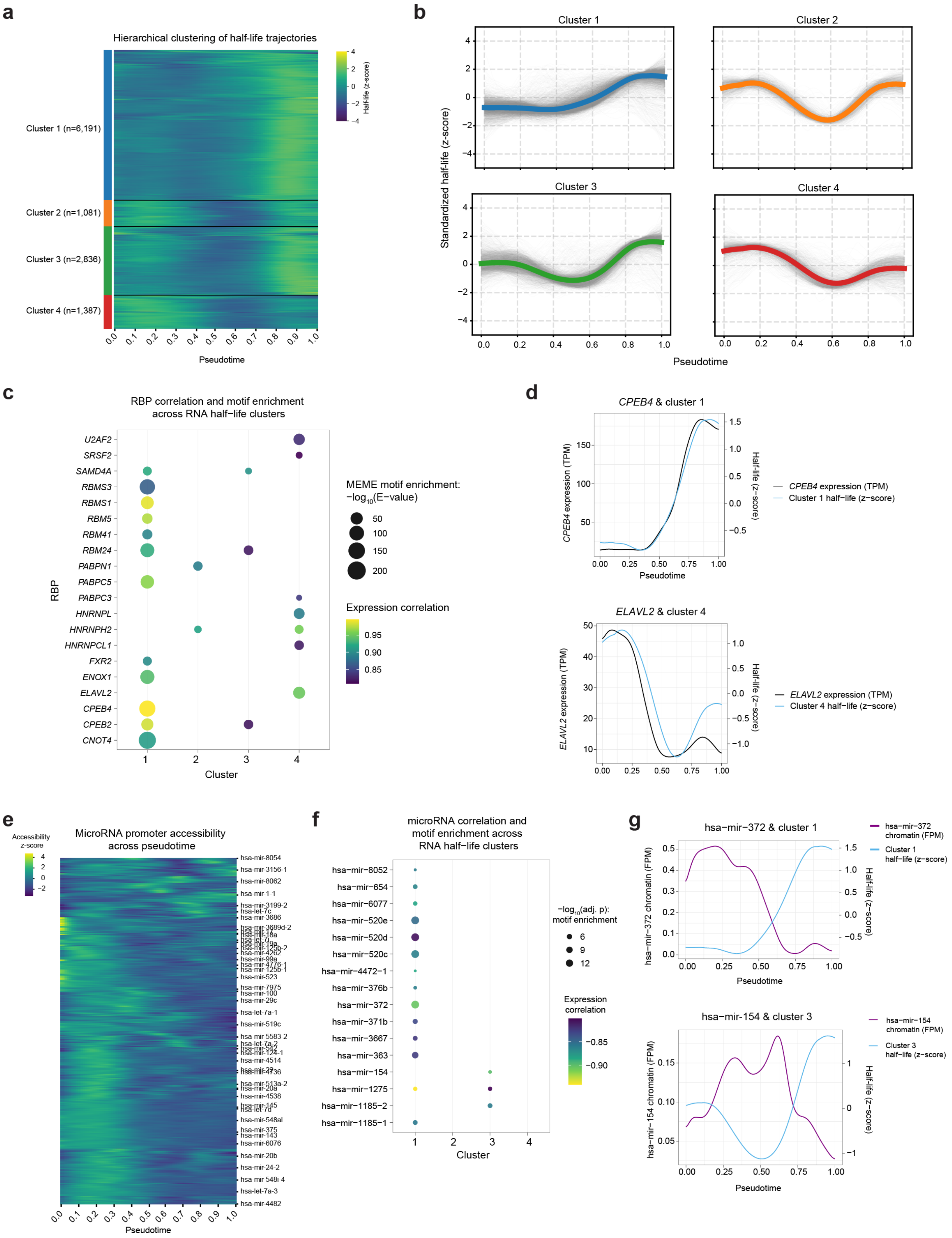


a
Hierarchical clustering of half-life trajectories
Cluster 1 (n=6,191)
Cluster 2 (n=1,081)
Cluster 3 (n=2,836)
Cluster 4 (n=1,387)
0.0 0.1 0.2 0.3 0.4 0.5 0.6 0.7 0.8 0.9 1.0
Pseudotime
4 2 0 −2 −4
Half-life (z-score)
b
Standardized half-life (z-score)
Cluster 1
4 2 0 −2 −4
Cluster 2
Cluster 3
4 2 0 −2 −4
0.0 0.2 0.4 0.6 0.8 1.0
Cluster 4
0.0 0.2 0.4 0.6 0.8 1.0
Pseudotime
c
RBP correlation and motif enrichment across RNA half−life clusters
RBP
U2AF2
SRSF2
SAMD4A
RBMS3
RBMS1
RBM5
RBM41
RBM24
PABPN1
PABPC5
PABPC3
HNRNPL
HNRNPH2
HNRNPCL1
FXR2
ENOX1
ELAVL2
CPEB4
CPEB2
CNOT4
1 2 3 4
Cluster
MEME motif enrichment: $-\log_{10}$(E−value)
50
100
150
200
Expression correlation
0.95
0.90
0.85
d
CPEB4 & cluster 1
CPEB4 expression (TPM)
150 100 50
Half−life (z−score)
1.5 1.0 0.5 0.0 −0.5
0.00 0.25 0.50 0.75 1.00
Pseudotime
CPEB4 expression (TPM)
Cluster 1 half−life (z−score)
ELAVL2 & cluster 4
ELAVL2 expression (TPM)
50 40 30 20 10
Half−life (z−score)
1.0 0.5 0.0 −0.5 −1.0
0.00 0.25 0.50 0.75 1.00
ELAVL2 expression (TPM)
Cluster 4 half−life (z−score)
e
MicroRNA promoter accessibility across pseudotime
Accessibility z-score
4 2 0 −2
hsa-mir-8054
hsa-mir-3156-1
hsa-mir-8062
hsa-mir-1-1
hsa-mir-3199-2
hsa-let-7c
hsa-mir-3686
hsa-mir-3689d-2
hsa-mir-17
hsa-mir-18a
hsa-let-7i
hsa-mir-19a
hsa-mir-125b-2
hsa-mir-4262
hsa-mir-99a
hsa-mir-4776-1
hsa-mir-125b-1
hsa-mir-523
hsa-mir-7975
hsa-mir-100
hsa-mir-29c
hsa-let-7a-1
hsa-mir-519c
hsa-mir-5583-2
hsa-let-7a-2
hsa-mir-542
hsa-mir-124-1
hsa-mir-4514
hsa-mir-22
hsa-mir-4736
hsa-mir-513a-2
hsa-mir-20a
hsa-mir-4538
hsa-mir-145
hsa-let-7d
hsa-mir-548al
hsa-mir-375
hsa-mir-143
hsa-mir-6076
hsa-mir-20b
hsa-mir-24-2
hsa-mir-548i-4
hsa-let-7a-3
hsa-mir-4482
0.0 0.1 0.2 0.3 0.4 0.5 0.6 0.7 0.8 0.9 1.0
Pseudotime
f
microRNA correlation and motif enrichment across RNA half−life clusters
hsa−mir−8052
hsa−mir−654
hsa−mir−6077
hsa−mir−520e
hsa−mir−520d
hsa−mir−520c
hsa−mir−4472−1
hsa−mir−376b
hsa−mir−372
hsa−mir−371b
hsa−mir−3667
hsa−mir−363
hsa−mir−154
hsa−mir−1275
hsa−mir−1185−2
hsa−mir−1185−1
1 2 3 4
Cluster
$-\log_{10}$(adj. p): motif enrichment
6
9
12
Expression correlation
−0.85
−0.90
g
hsa−mir−372 & cluster 1
hsa−mir−372 chromatin (FPM)
0.5 0.4 0.3 0.2 0.1 0.0
Half−life (z−score)
1.5 1.0 0.5 0.0 −0.5
0.00 0.25 0.50 0.75 1.00
Pseudotime
hsa−mir−372 chromatin (FPM)
Cluster 1 half−life (z−score)
hsa−mir-154 & cluster 3
hsa−mir−154 chromatin (FPM)
0.15 0.10 0.05
Half−life (z−score)
1 0 −1
0.00 0.25 0.50 0.75 1.00
Pseudotime
hsa−mir−154 chromatin (FPM)
Cluster 3 half−life (z−score)

**Supplemental Figure 12: Time-resolved analysis of RNA stability over human cardiac differentiation.** (a) Hierarchical clustering of RNA half-lives across differentiation pseudotime. Each gene is a row, and the heatmap displays z-score-scaled half-lives. We identified 4 clusters, with cluster 1 showing increased RNA half-lives during differentiation. (b) Overall half-life trajectories for each cluster, with the mean trend displayed in the colored line. (c) RNA binding proteins (RBPs) with significant motif enrichment in the 3’ UTRs of genes in each cluster and significant positive correlation to the mean RNA half-life trend per cluster. (d) Examples of two nominated RBPs contributing to cluster-specific RNA stability. (e) microRNA promoter accessibility across pseudotime. (f) microRNAs with significant seed sequence enrichment in the 3’ UTRs of genes in each cluster and significant negative correlation to the mean RNA half-life trend per cluster. (g) Examples of two nominated microRNAs contributing to cluster-specific RNA stability.

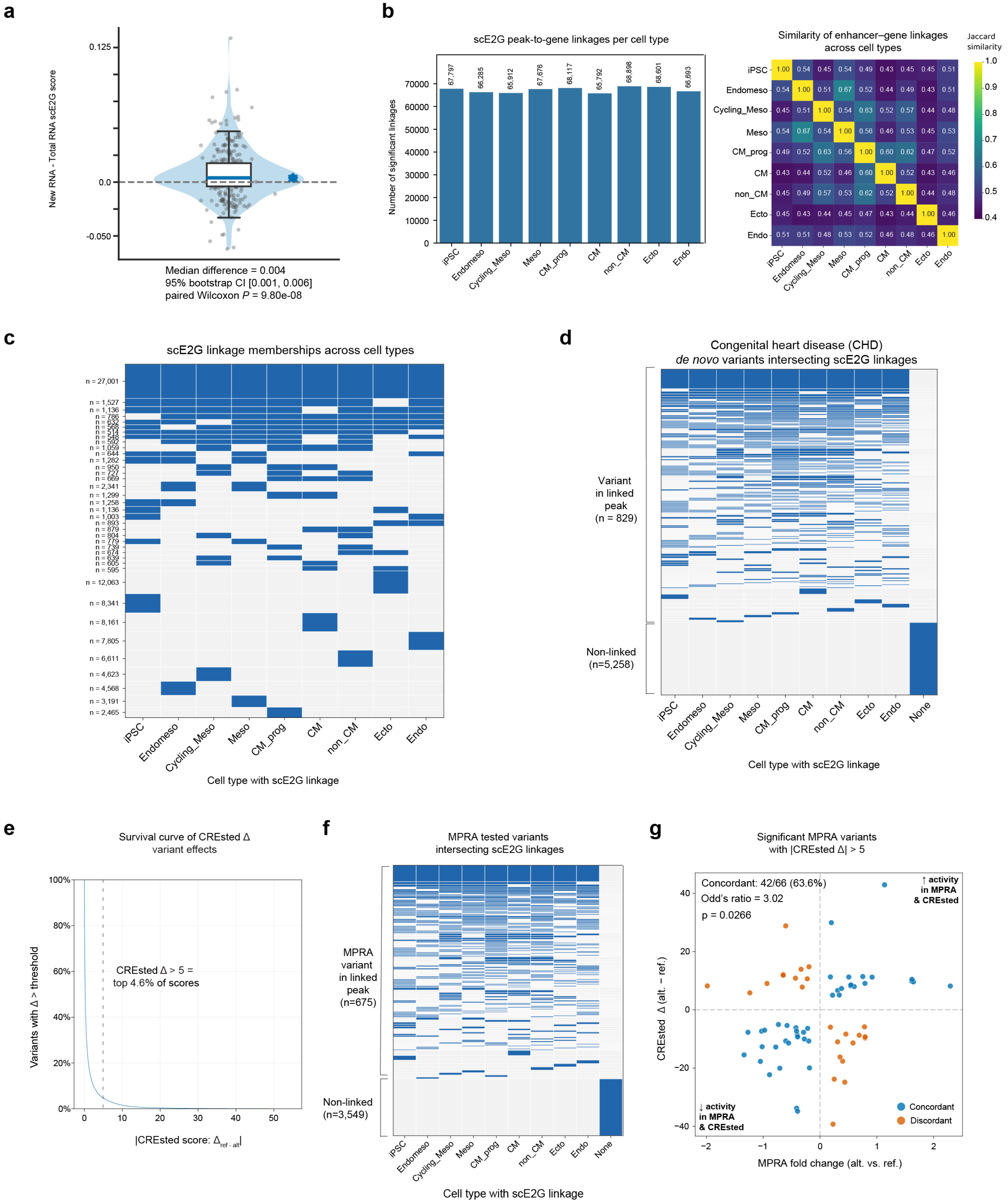


**Supplemental Figure 13: Cell-type-specific enhancer-to-gene linkages.** (a) Benchmark of new versus total RNA for enhancer–gene prediction in K562 scMultiome NT-seq data. For CRISPR-validated enhancer–gene pairs (n=309), the difference in scE2G score when element accessibility is linked to new RNA versus total RNA is shown. (b) Number of significant scE2G linkages for each cell type (left) and Jaccard similarity between enhancer–gene linkage sets across cell types (right). (c) scE2G linkages grouped by their presence across cell types. (d) Congenital heart disease (CHD) de novo variants from Xiao et al. 2024[8] intersected with scE2G-linked peaks. (e) Distribution of the absolute CREsted-predicted change in chromatin accessibility ($|\Delta|$) between alternate and reference alleles, shown as a survival curve. (f) MPRA-tested variants from Xiao et al. 2024[8] intersected with scE2G-linked peaks. (g) Concordance between the CREsted-predicted effect and the direction of effect for variants with significant MPRA activity ($p_{adj} < 0.05$).

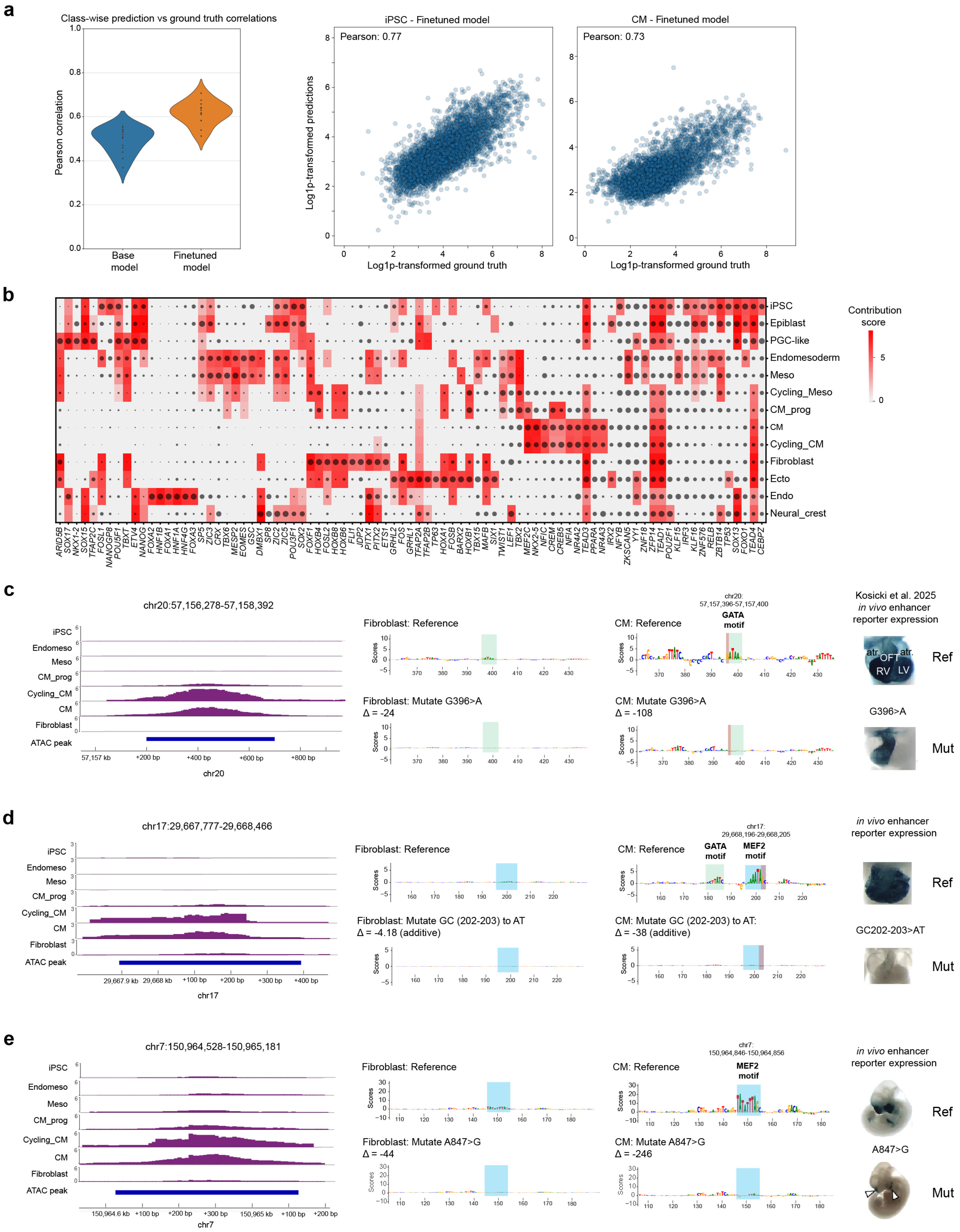

a
Class-wise prediction vs ground truth correlations
Pearson correlation
1.0
0.8
0.6
0.4
0.2
0.0
Base model
Finetuned model
iPSC - Finetuned model
Pearson: 0.77
Log1p-transformed predictions
8 6 4 2 0
0 2 4 6 8
Log1p-transformed ground truth
CM - Finetuned model
Pearson: 0.73
8 6 4 2 0
0 2 4 6 8
Log1p-transformed ground truth
b
iPSC
Epiblast
PGC-like
Endomesoderm
Meso
Cycling_Meso
CM_prog
CM
Cycling_CM
Fibroblast
Ecto
Endo
Neural_crest
ARID5B SOX17 NKX1-2 SOX15 TFAP2C FOSL1 NANOGP8 POU5F1 TBXT ETV4 NANOG FOXA2 HNF1B FOXA1 HNF1A HNF4G FOXA3 SP5 ZIC3 CRX TBX6 MESP2 EOMES GSC DMBX1 SP8 ZIC2 ZIC5 POU3F1 SOX2 FOXF1 HOXB4 FOSL2 HOXB8 HOXB6 FLI1 JDP2 PITX1 PITX2 ETS1 GRHL2 FOS GRHL1 TFAP2A TFAP2B TP63 HOXA1 FOSB BARX2 HOXB1 TBX15 MAFB SIX1 TWIST1 LEF1 TBX2 MEF2C NKX2-5 NFIC CREM CREB5 NFIA NR4A2 TEAD3 PPARA NR4A3 IRX2 NFYB ZKSCAN5 YY1 ZNF18 ZFP14 TEAD1 POU2F1 KLF15 IRF3 KLF16 ZNF576 RELB ZBTB14 TP53 SOX13 FOXO1 TEAD4 CEBPZ
Contribution score
5
0
c
chr20:57,156,278-57,158,392
iPSC 6
Endomeso 6
Meso 6
CM_prog 6
Cycling_CM 6
CM 6
Fibroblast 6 0
ATAC peak
57,157 kb +200 bp +400 bp +600 bp +800 bp
chr20
Fibroblast: Reference
Scores
10 5 0 −5
370 380 390 400 410 420 430
Fibroblast: Mutate G396>A
Δ = -24
Scores
10 5 0 −5
370 380 390 400 410 420 430
chr20:
57,157,396-57,157,400
GATA motif
CM: Reference
Scores
10 5 0 −5
370 380 390 400 410 420 430
CM: Mutate G396>A
Δ = -108
Scores
10 5 0 −5
370 380 390 400 410 420 430
Kosicki et al. 2025
in vivo enhancer reporter expression
atr. OFT atr.
RV LV
Ref
G396>A
Mut
d
chr17:29,667,777-29,668,466
iPSC 3
Endomeso 3
Meso 3
CM_prog 3
Cycling_CM 3
CM 3
Fibroblast 3 0
ATAC peak
29,667.9 kb 29,668 kb +100 bp +200 bp +300 bp +400 bp
chr17
Fibroblast: Reference
Scores
5 0 −5
160 170 180 190 200 210 220
Fibroblast: Mutate GC (202-203) to AT
Δ = -4.18 (additive)
Scores
5 0 −5
160 170 180 190 200 210 220
chr17:
29,668,196-29,668,205
GATA motif
MEF2 motif
CM: Reference
Scores
5 0 −5
160 170 180 190 200 210 220
CM: Mutate GC (202-203) to AT:
Δ = -38 (additive)
Scores
5 0 −5
160 170 180 190 200 210 220
in vivo enhancer reporter expression
Ref
GC202-203>AT
Mut
e
chr7:150,964,528-150,965,181
iPSC 6
Endomeso 6
Meso 6
CM_prog 6
Cycling_CM 6
CM 6
Fibroblast 6 0
ATAC peak
150,964.6 kb +100 bp +200 bp +300 bp 150,965 kb +100 bp +200 bp
chr7
Fibroblast: Reference
Scores
30 20 10 0 −10
110 120 130 140 150 160 170 180
Fibroblast: Mutate A847>G
Δ = -44
Scores
30 20 10 0 −10
110 120 130 140 150 160 170 180
chr7:
150,964,846-150,964,856
MEF2 motif
CM: Reference
Scores
30 20 10 0 −10
110 120 130 140 150 160 170 180
CM: Mutate A847>G
Δ = -246
Scores
30 20 10 0 −10
110 120 130 140 150 160 170 180
in vivo enhancer reporter expression
Ref
A847>G
Mut

**Supplemental Figure 14: Chromatin accessibility sequence-to-function analysis.** (a) Performance of finetuned CREsted models for each cell type against held-out data, compared to the performance of the base model. (b) TF motifs with highest contributions to chromatin accessibility in each cell type using CREsted, a sequence-to-function model for predicting cell-type-specific nucleotide-level contributions to chromatin accessibility. The dot size corresponds to gene expression in each cell type. (c) CREsted prediction for a cardiac enhancer of BMP7 whose in vivo activity was tested by Kosicki et al. 2025[9] in the mouse embryo. The G>A substitution disrupted the enhancer’s normal spatial activity pattern in vivo. Consistent with this observation, CREsted predicted that the substitution disrupts a GATA-family motif and markedly reduces chromatin accessibility, primarily in cardiomyocytes. (d) CREsted prediction for a cardiac enhancer of SSH2. A GC>AT substitution abolishes enhancer activity in the heart. CREsted predicts that these substitutions disrupt a MEF2 motif and reduce chromatin accessibility in cardiomyocytes. (e) CREsted prediction for a cardiac enhancer of KCNH2. The A>G mutation disrupted the enhancer’s normal spatial activity and is predicted to disrupt a MEF2 motif primarily in cardiomyocytes.

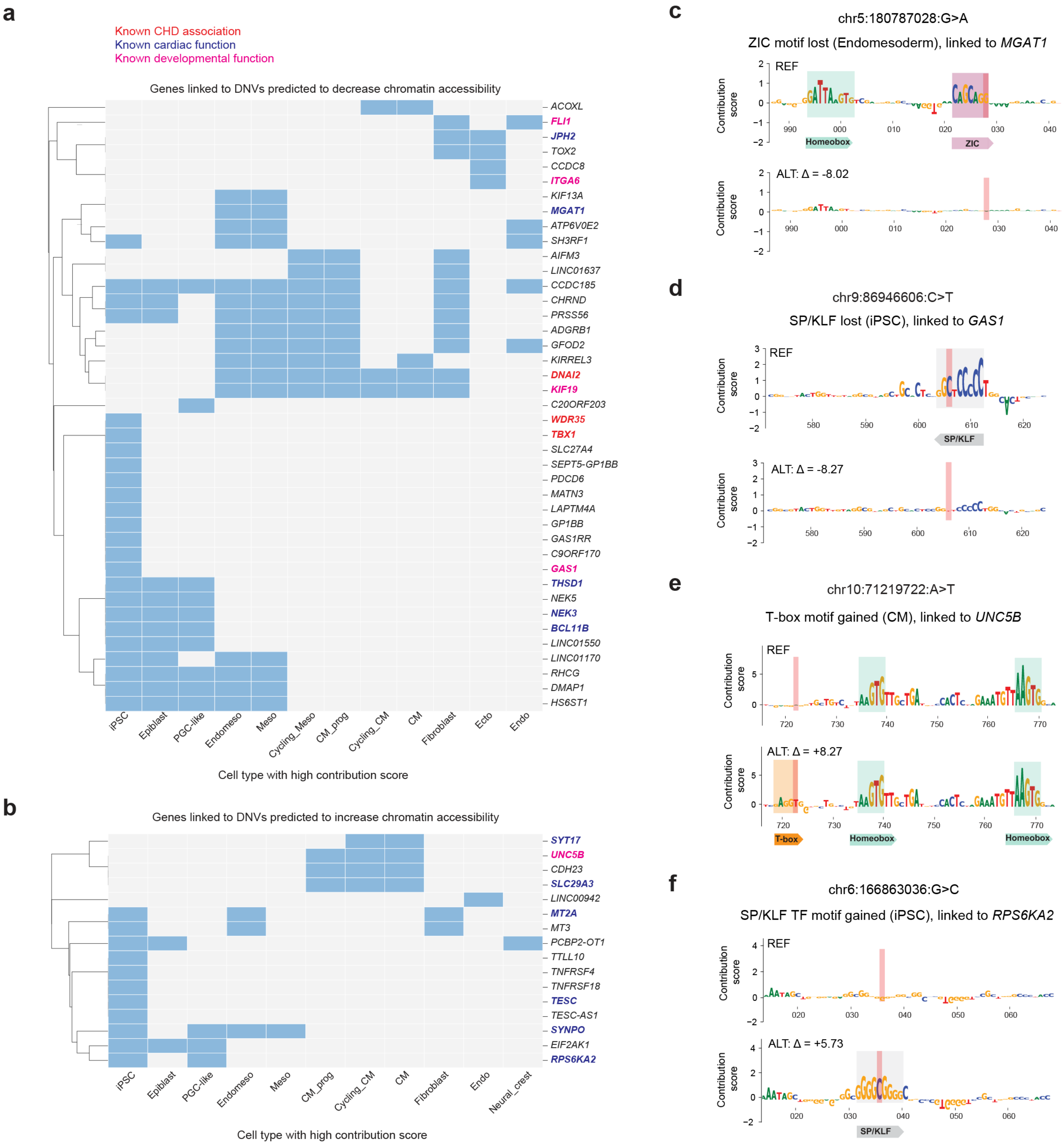



**Supplemental Figure 15: Genes linked to DNVs predicted to alter TF binding sites**. (a) Peak-to-gene linkages for peaks that contain DNVs that are predicted to disrupt TF motif binding sites and decrease chromatin accessibility. (b) Peak-to-gene linkages for peaks that contain DNVs that are predicted to create *de novo* TF motif binding sites and increase chromatin accessibility. (c-d) Examples of *in silico* mutagenesis predictions for CHD DNVs that are predicted to decrease chromatin accessibility by disrupting a TF binding site. (e-f) Examples of *in silico* mutagenesis predictions for CHD DNVs that are predicted to increase chromatin accessibility by creating a *de novo* TF binding site.
